# Genetic drivers of chromatin variation across the human pangenome

**DOI:** 10.64898/2026.12.09.772700

**Authors:** Anna Minkina, Annelise Y. Mah-Som, Benjamin J. Mallory, Adriana E. Sedeño-Cortés, Tiffany Tu, Christy W. LaFlamme, Shane J. Neph, Jane Ranchalis, Glenn Hickey, Adam M. Novak, Katherine M. Munson, Monica Padilla-Galvez, Brandy M. McNulty, Gretchen Smith, Harshleen Chawla, Laura B. Scheinfeldt, Matthew W. Mitchell, Robert S. Fulton, Karen H. Miga, Lea M. Starita, Saori Sakaue, Human Pangenome Reference Consortium, Mitchell R. Vollger, Andrew B. Stergachis

## Abstract

Non-coding genetic variation shapes human traits and disease risk largely by altering gene regulatory elements, yet the framework used to interpret it predates complete genome assemblies and long-read epigenomics. Currently, chromatin is measured against a single linear haploid reference, so any regulatory element or genetic variant that cannot be placed on that reference is invisible. Here, we measured chromatin accessibility and protein occupancy using Fiber-seq across 78 human haplotypes within each donor’s own diploid assembly and compared these measurements using a pangenome graph. Nine percent of accessible regulatory elements fall within sequence absent from GRCh38, and structural variation is the leading genetic contributor to haplotype-selective accessibility across the pangenome. We resolved driver variants at 3,233 elements and experimentally tested 5,204 alleles, finding that at 79% of peaks whose haplotypes differed at additional variants, the driver variant acts independently of the surrounding haplotype. Driver variants concentrate within the MHC class II region, where distinct variants within the XL9 insulator act non-additively to control occupancy at a CTCF element, and where a reference-absent retroviral insertion creates a second occupied CTCF element associated with reduced *HLA-DQB1* expression. Genetic diversity across the MHC region therefore reshapes regulatory architecture as well as peptide-binding sequence.

## Introduction

Non-coding genetic variation plays a central role in what makes us human^1^ and can drive human traits and disease risk, largely by altering the regulatory elements that control gene expression^2,3^. Interpreting such variation rests on large catalogs of candidate cis-regulatory elements (cCREs), which have illuminated the regulatory landscape of the human reference genome^4^. Yet that reference is known to be substantially incomplete, with recent complete telomere-to-telomere (T2T) human genomes resolving the ∼8% of every person’s genome that GRCh38 does not represent^5,6^, and pangenomes contributing over 100 megabases of euchromatic polymorphic sequence absent from that reference. These newly resolved segments contain many genes involved in both common and rare disease risk^7–9^, and allow accurate reconstruction of genetically complex loci such as the major histocompatibility complex (MHC) region, which is central to many human diseases^10^. As the genetic content of these regions comes into focus, what remains unresolved is how variants within them affect genome function, and specifically gene regulation.

Our current paradigm for resolving how non-coding genetic variants impact genome function predates complete genomes and long-read epigenomics, and has not been rebuilt around them. Observational approaches rest largely on quantitative trait loci (QTL) mapping, which treats a molecular phenotype as a quantitative trait and associates it with genotype across a population. This demands that each sequencing read be assignable to a unique position in a common linear haploid reference, and that both the regulatory element and its causal variant be represented within that reference. Neither condition can be satisfied at the many loci that no single linear haploid reference can represent, where structural variation between individuals instead requires a graph-based representation of the genome^11^. Within such loci, a regulatory element may be disrupted on one haplotype or absent from it altogether, outcomes that QTL models do not accommodate. These conditions also cannot be satisfied in highly polymorphic loci, where haplotypes can differ at dozens of positions within a cCRE of only a few hundred base pairs, obscuring which variant drives the signal. These models further estimate a single effect per individual, one that necessarily mixes the contributions of both haplotypes. This limitation is inherited from the underlying measurement, as short-read chromatin assays^12,13^ generate fragments that are frequently too short to carry the heterozygous variants needed to assign reads to a haplotype, and the allele-specific signal that can be recovered is often confounded by mapping artifacts^14^. Complete genome assemblies and long-read single-molecule epigenomic measurements^15^ jointly lift these constraints, as chromatin can now be measured within each individual’s own diploid sequence, on molecules long enough to be assigned directly to their haplotype of origin^16,17^. However, measuring features across multiple native assemblies, and thus different genomic coordinate systems, requires the development of pangenome-based comparative analysis tools to associate genetic variation with regulatory patterns and functional outcomes.

Observation alone, however, cannot establish the causality of variants associated with altered gene regulatory patterns, and perturbational approaches largely rest on high-throughput reporter assays, which require no reference but systematically reduce regulatory function to one measure: the capacity of a candidate sequence to enhance a minimal promoter^18,19^. Such assays report transcriptional output rather than the chromatin architecture and protein occupancy that the observational data implicated, so a variant that profoundly reshapes chromatin in its endogenous context can register no signal at all, whether because the element acts through insulation or repression rather than activation, or because its activity depends on the identity of the core promoter it engages^20^. The alternative, editing variants into their endogenous loci with CRISPR and assaying chromatin with short reads^21^, measures the right phenotype in the right context, but remains low throughput and inherits the limitations of short-read measurements. Plasmid-based single-molecule epigenomic measurement avoids both compromises^22^, as it reports chromatin architecture and protein occupancy, the same phenotype measured in the endogenous genome, across thousands of sequences at once.

Here we apply Fiber-seq across 78 haplotypes from the HPRC2 cohort, measuring chromatin accessibility along each donor’s own native diploid genome assembly. To compare these measurements across donors without requiring a common linear haploid reference, we developed *bonFIRE*, a graph-based approach for resolving chromatin across a pangenome. We then built a high-throughput plasmid Fiber-seq reporter to experimentally test >5,000 alleles associated with altered chromatin across the HPRC2 cohort, disentangling how complex variants within the pangenome impact chromatin. Together, these approaches show that over 9% of cCREs in these samples lie in regions absent from GRCh38, and that structural variation is the leading genetic contributor to altered cCREs across the human pangenome. We further resolve and validate driver variants altering chromatin at 3,233 regulatory elements, which are enriched for lead GWAS variants and for proximity to genes with allele-selective expression, and are densely concentrated within the MHC region. Within the MHC region, we separate the contributions of coding and non-coding variation to altered chromatin, establishing that genetic diversity across this locus drives divergent gene regulation and suggesting how non-coding variation should inform human leukocyte antigen (HLA) allele typing. This work charts a new paradigm for resolving how non-coding genetic variants impact genome function, built on complete genomes and long-read epigenomics.

### Mapping the chromatin epigenome across the human pangenome

To map the chromatin epigenome across the human pangenome, we generated Fiber-seq data from lymphoblastoid cell lines (LCLs) derived from 39 individuals (78 haplotypes) with diploid genome assemblies, comprising 38 individuals from HPRC2 as well as HG002 (**Fig. 1a, Supplementary Fig. 1a**), spanning the genetic ancestries represented within HPRC2^11^ (**Fig. 1b**). Fiber-seq uses a nonspecific *N*^6^-adenine methyltransferase to stencil protein occupancy along individual chromatin fibers^15^, and long-read sequencing of that stencil reads these architectures at near-nucleotide resolution across multi-kilobase molecules, recording the chromatin state of each fiber alongside the genetic sequence underlying it. We recently developed the Fiber-seq Inferred Regulatory Element (FIRE) framework, which identifies accessible chromatin elements on individual Fiber-seq molecules, aggregates these to call accessible chromatin peaks *de novo* along a reference genome (FIRE peaks), and quantifies the activity of each peak as the percentage of fibers actuated there (percent actuation)^16^. Here, instead of aligning these data to a common reference such as GRCh38, we mapped each donor’s Fiber-seq reads to that donor’s own diploid assembly and called FIRE peaks (5% FDR) within native assembly space. This retains the donor-specific sequence absent from any single linear reference, but it also means that every haplotype occupies its own coordinate system, so accessibility cannot be compared across donors directly.

**Figure 1.**
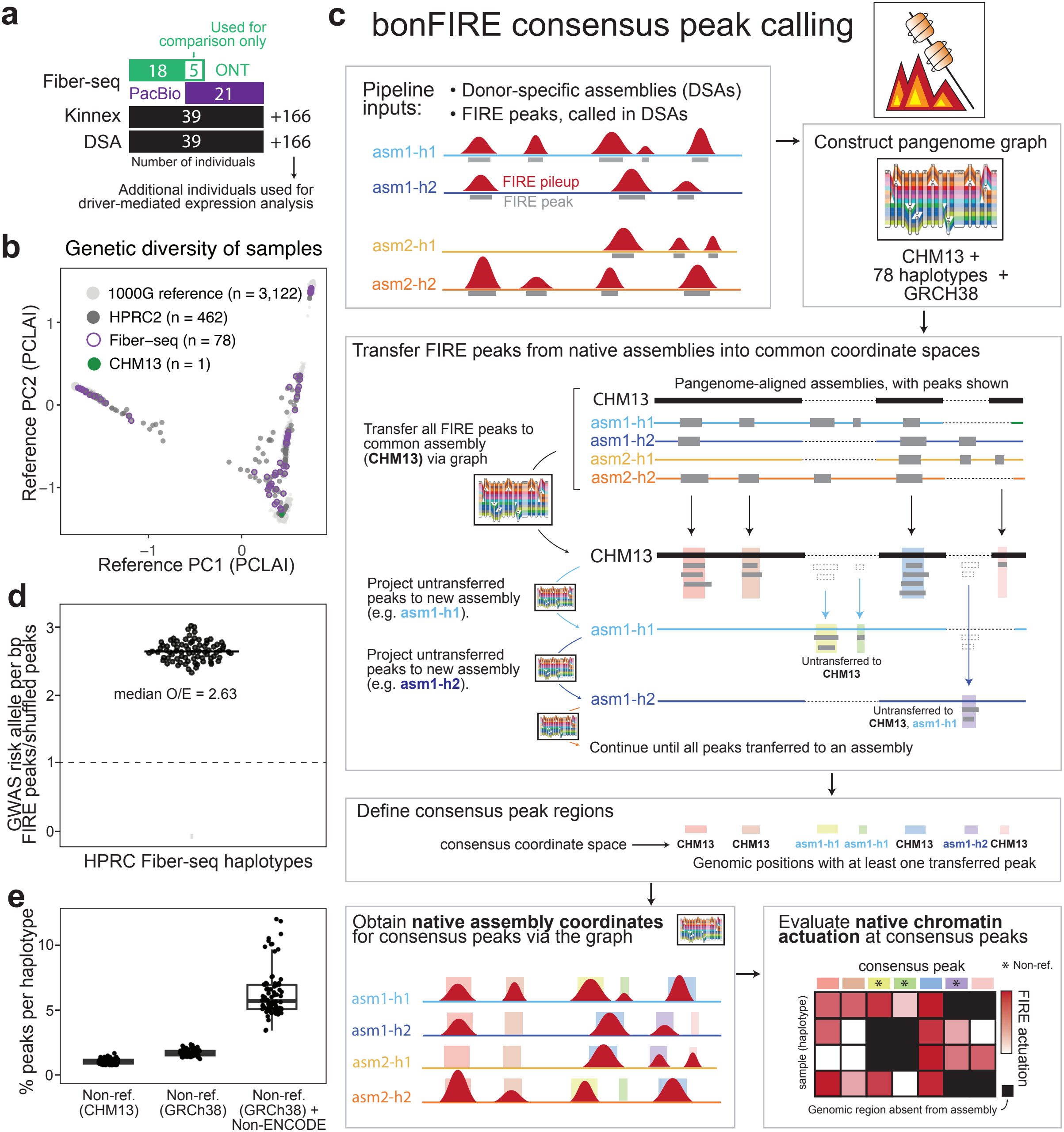
Data overview and consensus peak calling for natively measured comparative Fiber-seq analysis. **a**, Overview of analyzed data types: donor-specific assemblies (DSAs), RNA-seq (kinnex), and Fiber-seq. Five Fiber-seq samples were sequenced via both PacBio and ONT. ONT samples from these pairings were used only for technology comparison (**Supplementary Fig. 1d,e**) and omitted from subsequent analysis. **b,** Population structure distribution of 76 HPRCv2 haplotypes with Fiber-seq data and HG002 (purple) overlaid on all HPRCv2, and 1000 Genomes samples. **c,** Schematic of *bonFIRE* consensus peak-calling approach. **d**, The rate of GWAS risk alleles (per bp) carried by each haplotype within its FIRE peaks, divided by the rate in the same peaks randomly shuffled across GRCh38 (10 shuffles). Points are haplotypes, colored by sequencing platform. The black line marks the median. The dashed line marks no enrichment. **e**, Percent of peaks per haplotype (78 total) which are non-reference relative to CHM13, non-reference relative to GRCh38, and those which do not overlap annotated ENCODE4 cCREs. Boxplot indicates median (center line), and the interquartile range (25%-75%).

To enable comparisons between individuals, we developed *bonFIRE*, an approach for genome-wide comparative analysis of chromatin measured in native assembly space (**Fig. 1c**). We first constructed a pangenome graph spanning 80 haploid assemblies, comprising the 78 haplotypes from the Fiber-seq samples together with CHM13 and GRCh38 assemblies, establishing genome-wide homology among them. Building on the *vg* toolkit, we then assembled a set of functions for projecting chromatin features called in one assembly onto any other through this graph (**Supplementary Fig. 2a**). To do so, we introduced synthetic alignment records that tile each assembly and carry chromatin features (*e.g.,* peaks) as BAM tags using *fibertools*, so chromatin features can move between assemblies using the same graph operations as sequencing reads (*vg* inject and surject). We then extended *vg* to preserve these custom tags through injection and surjection so that the chromatin features can be extracted on any destination haplotype. Finally, we reincorporated contigs that failed to align during graph construction as separate paths, allowing every natively called chromatin feature to have a position in the graph. Using these synthetic alignments, we first transfer the full set of natively called FIRE peaks to a single shared coordinate space, in this case CHM13. Peaks that fail to transfer (e.g., due to genuine structural variation between the native and target assembly) are re-anchored to a new shared space (*i.e.*, the assembly carrying the most non-transferred peaks), and this is repeated until every native peak has been placed, avoiding having to discard any peak. We then define a set of consensus peaks – a set of positions across anchor spaces with regulatory signal in at least one sample. Projecting this consensus set back through the graph onto all the haplotypes then produces a set of homologous loci associated with each consensus peak across assembly spaces. We then quantify accessibility at each consensus peak directly from natively measured base-level FIRE pileup data, yielding a percent actuation value for each consensus peak on every haplotype where the homologous locus exists, regardless of whether a peak was originally called there. Together, this renders chromatin measured across 78 distinct coordinate systems immediately tractable for in-depth comparative analysis. *bonFIRE* additionally returns metadata to streamline downstream analysis, including assembly-specific coordinates and native peak sequence for all consensus peaks, positioning of non-reference peaks relative to a reference coordinate space, and consensus peak coordinates in an optional secondary reference space (e.g., GRCh38) (**Supplementary Fig. 2b**).

Application of *bonFIRE* across these HPRC Fiber-seq datasets identified 568,430 consensus peaks across all 78 haplotypes, with a median of 80,374.5 of these consensus peaks being actuated on each haplotype (**Supplementary Fig. 1b**). To assess the reproducibility of these peaks, 5 of the 39 individuals were sequenced using both PacBio and ONT long-read sequencing, which revealed strong concordance across replicates (**Supplementary Fig. 1d**). Furthermore, this approach improved the consistency of peaks called across samples sequenced to different depths (**Supplementary Fig. 1b**). Finally, these consensus peaks were enriched for GWAS lead variants (**Fig. 1d and Supplementary Fig. 1e**), as expected for accurately annotated open chromatin, and overlapped cCREs annotated by ENCODE4 at a median of 94.3% of peaks per haplotype (**Fig. 1e**). Together, these results indicate that *bonFIRE*-based mapping of chromatin across the pangenome recovers the established regulatory landscape while also extending beyond it.

### Regulatory elements hidden from reference-based catalogs

Because *bonFIRE* accounts for every natively called peak irrespective of whether it has a coordinate in any other assembly, this map includes cCREs that localize to sequences absent from commonly used haploid references, which are the foundation for all existing cCRE catalogs. Of the 568,430 consensus peaks, 7.9% are present within regions absent from the CHM13 reference and 9.0% within regions absent from the GRCh38 reference (44,959 and 51,111 peaks, respectively, **Supplementary Fig. 1c**). Of those peaks deemed non-reference relative to CHM13, 89% fall within a genomic region unique to a single haplotype (**Supplementary Fig. 3a**). Consistent with this, on a per-haplotype basis, a median of 815 peaks (1.1%) and 1,384 peaks (1.6%) fall within regions absent from CHM13 and GRCh38, respectively (**Supplementary Fig. 1b,c**), such that every individual harbors cCREs not placeable on either linear reference. Furthermore, non-reference peaks continued to accumulate with each additional haplotype (**Supplementary Fig. 3b**), indicating that 9.0% represents a lower bound on the fraction of the human chromatin epigenome lying outside the GRCh38 linear reference.

Consensus peaks residing in genomic regions absent from the CHM13 assembly (*i.e.,* non-reference peaks) are distributed throughout the genome, and are most enriched at pericentromeric, telomeric, and acrocentric regions (**Fig. 2a**). A median of 60.5% of non-reference peaks per haplotype localize to segmental duplications, versus 4.9% of reference peaks (**Fig. 2b**), and these peaks are likewise enriched at rRNA, satellite, and simple repeat elements (**Fig. 2c**). As the sequences newly represented within the pangenome are often considered to be gene-poor and heterochromatic, these non-reference peaks might be expected to be functionally inert. Instead, non-reference peaks are enriched at gene promoters relative to reference peaks (median of 30.9% versus 25.1%; **Fig. 2d**) and are overall distributed closer to their nearest gene promoter (**Supplementary Fig. 3c**), indicating that they occupy regulatory positions at least as proximal to genes as their reference-represented counterparts. These promoter accessibility measurements in turn enabled a companion study to reclassify 236 annotated pseudogenes within segmental duplications as protein-coding genes, with accessible promoters strongly enriched among the reclassified pseudogenes relative to those that remained inactive^23^. These consensus peaks hidden from existing catalogs are therefore positioned to act on gene expression within regions that short-read technologies have historically been unable to assemble or map accurately.

**Figure 2.**
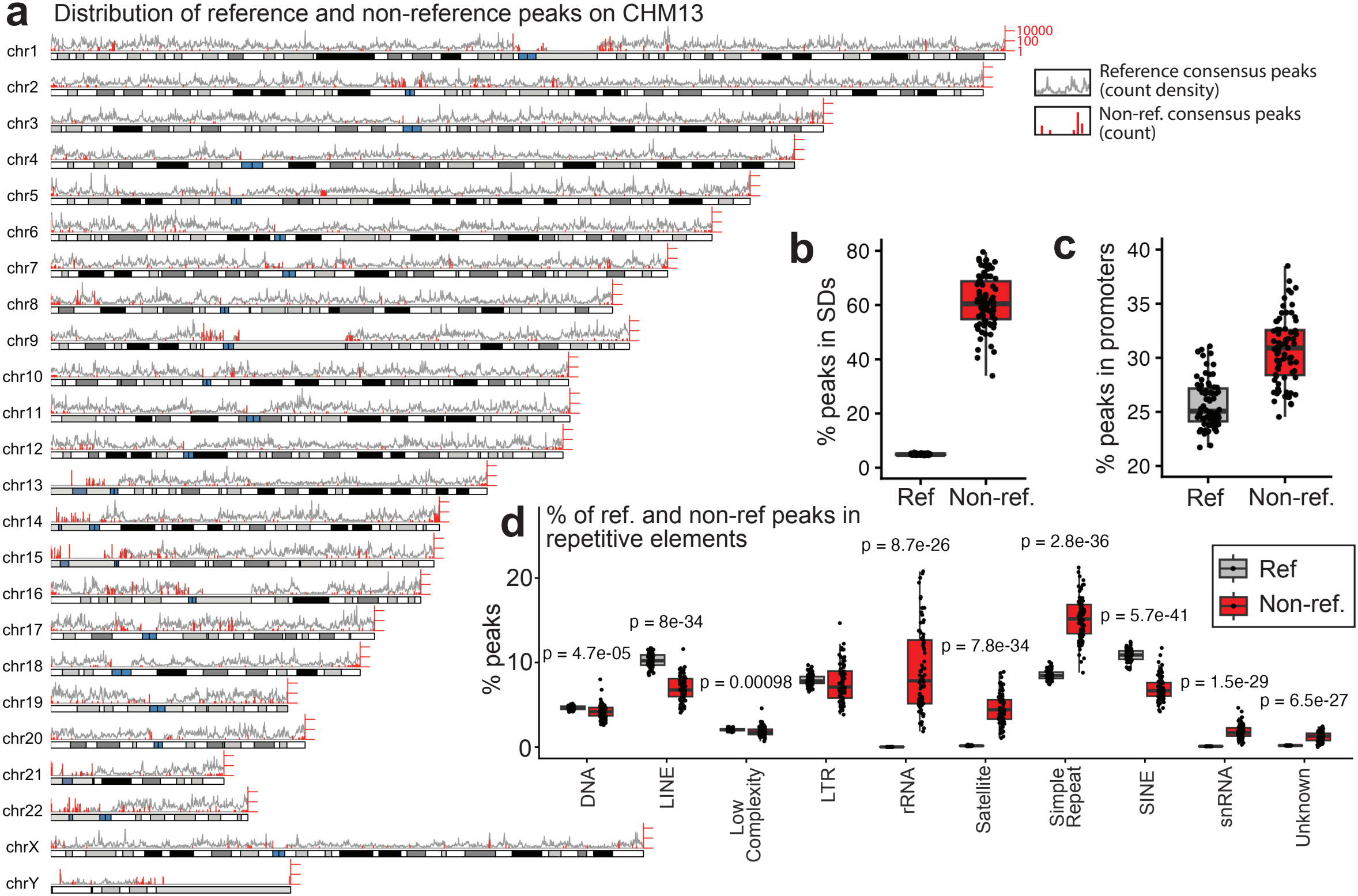
Distribution of reference and non-reference peaks across genomic features. **a,** An ideogram of CHM13 showing the count density of reference peaks (gray) and the counts of non-reference peaks (red), placed on the CHM13 assembly based on relative locations of reference and non-reference peaks in native assembly spaces. Non-reference peaks in the same relative locations are stacked, with counts represented on a log10(Num non-reference peaks+1) scale. Reference peak density plot is shown in a linear scale. **b,** Percent of peaks per haplotype (n=76), excluding HG002, lying within segmental duplications in reference and non-reference regions evaluated in native assemblies (Mean paired difference 56.1; 95% CI [53.9, 58.3], paired two-sided Student’s *t*-test p < 2.2 × 10^−16^). **c**, Percent of peaks per haplotype (n = 76) within gene promoters evaluated in native assemblies (Mean paired difference 4.91; 95% CI [4.43, 5.40], paired two-sided Student’s *t*-test p < 2.2 × 10^−16^). **d**, Percent of peaks per haplotype (n = 76) lying in various repetitive element classes relative to the total number of peaks in reference and non-reference regions in that haplotype. Paired two-sided Student’s *t*-test p-values shown. All boxplot center lines represent medians and box outline represents the interquartile range (25%-75%). See methods for further detail on annotations used for these analyses.

### Haplotype-selective chromatin accessibility is driven largely by structural variation

Before quantifying how the chromatin epigenome varies across individuals, we first sought to evaluate how the two haplotypes within a single genome differ, because, in this situation, cell type, environment, and trans-acting factors are all automatically matched. Within each individual, we compared the percent actuation of each consensus peak between its two haplotypes (**Fig. 3a**) and called haplotype-selective chromatin accessibility (HSCA) on autosomal peaks where actuation differed by at least 25% and reached significance (two-sided Fisher’s exact test, P ≤ 0.05), or where the element was absent from one haplotype owing to structural variation (Methods). Using the pangenome graph, we separated HSCA peaks into three classes based on the underlying genetic differences within the peak (**Fig. 3a**): (1) HSCA-noVar peaks, which carry identical sequence on both haplotypes; (2) HSCA-var peaks, which differ by single-nucleotide variants or small indels; and (3) HSCA-SV peaks, which lack 1:1 homologous sequence on the opposite haplotype.

**Figure 3.**
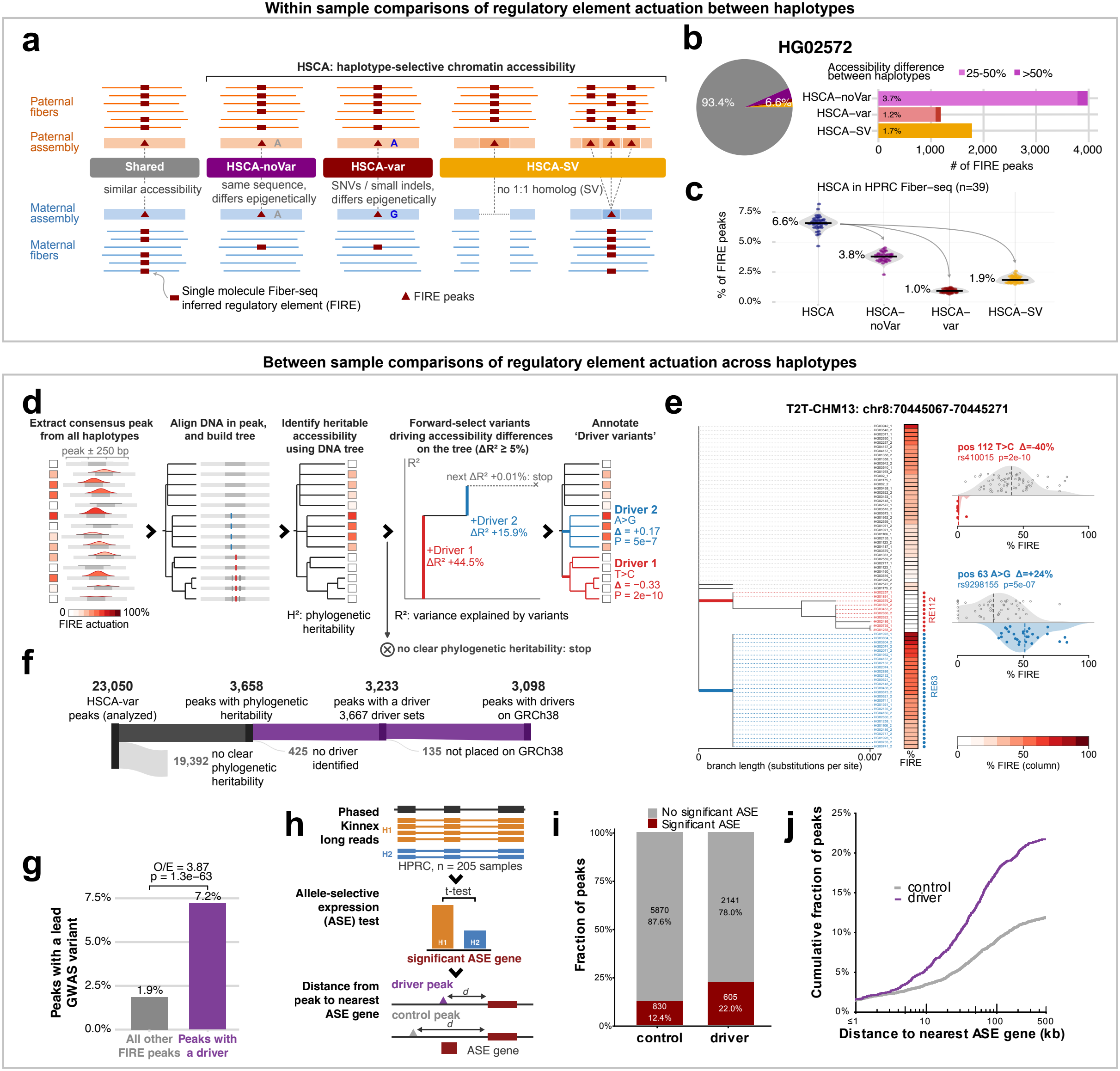
Haplotype-selective chromatin accessibility (HSCA) within individuals and variants associated with accessibility across haplotypes. **a,** Schematic of HSCA in HPRC Fiber-seq samples. HSCA is defined using a Fisher exact test (P < 0.05) and at least a 25% difference in FIRE actuation. **b,** HSCA in HG02572 testable FIRE peaks. HSCA peaks per class, shaded by actuation difference. **c,** Testable FIRE peaks with HSCA per individual (n = 39), with the median line and value drawn. **d**, phylo-FIRE workflow. **e,** Example phylo-FIRE peak at T2T-CHM13 chr8:70,445,067-70,445,271 (tree, RE ± 250 bp). Left, tree and percent actuation of 78 haplotypes with driver variants, clades highlighted in red and blue. Right, distributions of percent FIRE actuation for non-driver haplotypes (gray) and drivers. Dashed lines represent the mean. **f,** FIRE peaks at each phylo-FIRE step. **g,** Percentage of driver and other FIRE peaks with a lead GWAS variant (*P* < 5 × 10⁻); O/E, ratio of observed and expected; *P*, two-sided Fisher’s exact test. **h,** Schematic of allele-selective expression (ASE) test on 205 HPRC individuals. **i,** Fraction of driver and control peaks (*Methods*) with (red) or without (gray) an ASE gene within 500 kbp. **j**, Cumulative fraction of peaks in **i** by distance to nearest ASE gene.

In the median individual, 6.6% of testable FIRE peaks, defined as those with at least 10-fold coverage on both haplotypes (Methods), showed HSCA (**Fig. 3b,c**). The two largest classes were HSCA-noVar at 3.8%, consistent with the somatic epimutations we have described previously^16^, and HSCA-SV at 1.9%, of which 72.0% reside within segmental duplications. Neither class is readily identified by short-read epigenomic approaches, as phasing a short read requires a heterozygous variant within the read, which HSCA-noVar elements by definition lack. Conversely, at HSCA-SV sites, the two haplotypes diverge so extensively that short-read-based measurements are confounded by mismapping artifacts. Fiber-seq resolves both, as each molecule spans enough flanking sequence to be confidently placed and phased within each donor’s own assembly. Together, these findings indicate that structural variants, which have been largely hidden from prior linear reference-based studies, play an outsized role in modulating haplotype-selective chromatin accessibility, accounting for more HSCA peaks than all single-nucleotide and small indel variation combined.

### Resolving small-variant drivers of regulatory element actuation across the pangenome

Structural variation accounts for the largest genetic share of haplotype-selective accessibility, yet single-nucleotide variants and short indels constitute the overwhelming majority of human genetic variation, including the large majority of trait-associated variants identified to date. We therefore asked which of these small variants alter chromatin actuation across the pangenome. Rather than associating actuation with genotype across a population, we developed phylo-FIRE, which exploits the evolutionary relationships among haplotypes at each individual element (**Fig. 3d,e** and Methods). For each consensus peak, phylo-FIRE aligns the regulatory element together with 250 bp of flanking sequence across all 78 haplotypes and builds a maximum-likelihood phylogeny. We then estimate the phylogenetic heritability (H^2^) of percent actuation using a Bayesian phylogenetic mixed model^24,25^, which separates peaks where accessibility tracks the underlying sequence from those that vary independently of it. Within heritable peaks, we identify the variable sites explaining actuation by forward selection, adding sites iteratively as long as each explains at least 5% additional variance in order to resolve multiple contributing variants (Methods). We term these variants (or a set of perfectly linked variants) that contribute to changes in actuation across haplotypes “driver variants.” Applying phylo-FIRE to the 23,050 autosomal consensus peaks showing HSCA-var in at least one individual, 3,658 showed evidence of phylogenetic heritability, and for 3,233 of these we identified at least one specific driver variant (3,667 driver variants in total; **Fig. 3f**).

We next assessed whether these driver variants are functionally consequential beyond their putative role in modulating chromatin accessibility. Peaks carrying driver variants (“driver peaks”) were 3.9-fold enriched for lead GWAS variants relative to other FIRE peaks (7.2% versus 1.9%; two-sided Fisher’s exact test, *p* = 1.3×10^−63^; **Fig. 3g**), indicating that genome-wide association signals are concentrated at regulatory elements whose actuation responds to local sequence variation. To address whether driver variants have consequences for gene expression, we used Kinnex long-read RNA sequencing from 205 HPRC individuals to assess haplotype-selective expression surrounding these driver variants. For each peak harboring driver variants, we identified all protein-coding genes within 500 kb. Within individuals heterozygous for the driver allele, we then compared expression of each gene between the haplotype carrying that allele and the haplotype lacking it, testing only peak-gene pairs with at least five heterozygous individuals (two-sided paired *t*-test, Benjamini-Hochberg FDR < 0.05; **Fig. 3h**; Methods). As controls, we used heterozygous FIRE peaks lacking both HSCA and driver variants, matched for heterozygote count and percent actuation (Methods). Of the 2,746 peaks harboring driver variants with sufficient phased long-read RNA (Methods), 22% (605/2,746) lay within 500 kb of at least one gene showing significant allele-selective expression (ASE), compared with 12.4% (830/6,700) of control peaks (*P* < 2×10^−16^, two-sided Fisher’s exact test; **Fig. 3i**). Driver peaks were also consistently more proximal to ASE genes across the 500-kb window (*P* < 2×10^−16^, log-rank test; **Fig. 3j**). Together, these orthogonal analyses indicate that phylo-FIRE recovers sequence variation across the pangenome with putative consequences for both gene expression and complex traits. However, both remain correlative, and establishing that a driver variant is sufficient to alter chromatin accessibility requires testing driver and non-driver alleles outside their native haplotype background.

### Driver variants act autonomously within complex haplotypes

To systematically test whether a driver variant alone is sufficient to alter chromatin along these haplotypes, we leveraged plasmid Fiber-seq^22^, which maps chromatin architecture along any sequence carried on a plasmid. We previously established that plasmid chromatin architectures can recapitulate those at the corresponding endogenous locus for most elements tested, and that reading plasmid chromatin along single molecules resolves functional effects that bulk reporter assays average away. First, we optimized plasmid Fiber-seq for use with complex libraries, enabling thousands of genetically distinct plasmids to be assayed within a single reaction (**Supplementary Fig. 4a**). This allowed us to assay a library spanning 2,501 consensus FIRE peaks that each harbor a candidate driver variant. For each driver peak, we generated separate plasmids carrying each of its two natural alleles, the driver and non-driver haplotypes. Where these haplotypes also differed at other variants within the element, we generated two further plasmids carrying synthetic alleles in which the driver variant was swapped between them. This library was transfected into HEK293T cells and subjected to plasmid Fiber-seq followed by PacBio HiFi sequencing, yielding sufficient coverage at 2,179 driver peaks spanning 5,204 plasmid alleles (**Fig. 4a**).

**Figure 4.**
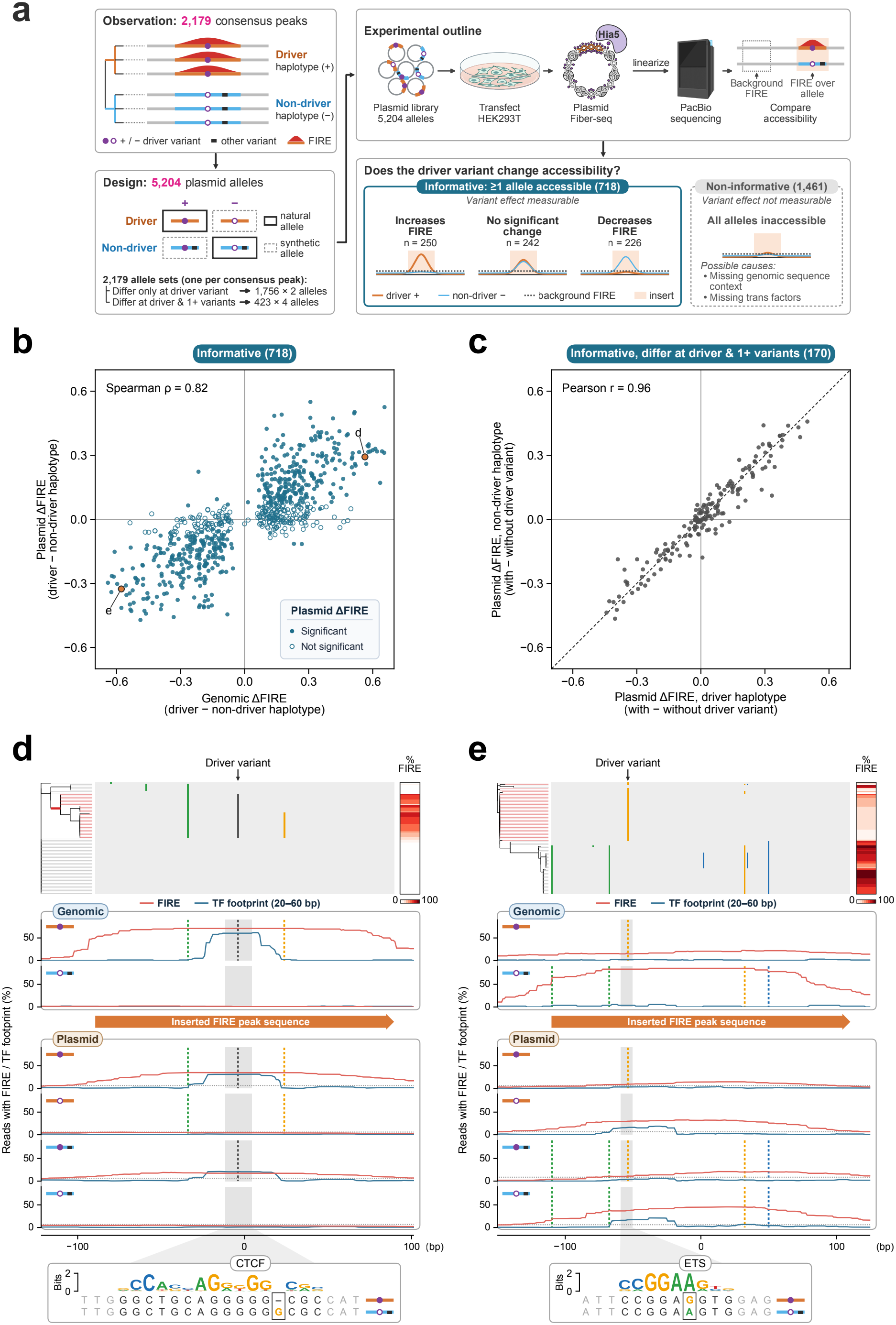
Plasmid Fiber-seq validates variants driving haplotype-selective FIRE. **a**, Plasmid Fiber-seq library design and assay workflow. Top left, schematic of a consensus FIRE peak with driver (+) and non-driver (−) haplotypes (carrying or lacking the driver variant, respectively). Bottom left, alleles synthesized per peak: two natural alleles (solid boxes) and, when haplotypes also differ at other variants (black marks), two synthetic alleles (dashed boxes) swapping the driver variant. Top right, experimental outline in HEK293T cells, comparing FIRE over each allele with background FIRE in a plasmid-backbone window on the same reads. Bottom right, classification of peaks as informative (at least one natural allele more accessible than background; one-sided exact McNemar test, Benjamini–Hochberg (BH) *q* < 0.05) or non-informative, and grouping of informative peaks by natural-allele ΔFIRE (two-sided Fisher’s exact test, BH *q* < 0.05). **b**, ΔFIRE (driver minus non-driver haplotype) on plasmids versus in HPRC lymphoblastoid cell lines (LCLs) across informative peaks (*n* = 718). Filled and open circles denote significant and non-significant plasmid ΔFIRE (as in **a**), respectively; orange points mark the peaks in **d** and **e**. Spearman ρ = 0.82 (95% CI 0.80–0.84), *p* = 3×10^−177^; Pearson *r* = 0.81 (95% CI 0.79-0.83), *p* = 7×10^−168^, CIs from 10,000 bootstrap resamples of peaks. **c**, Driver variant effect (plasmid ΔFIRE, with minus without the driver variant) on the driver (*x* axis) versus non-driver (*y* axis) haplotype at informative four-allele peaks (*n* = 170 of 414 four-allele peaks with ≥150 reads per allele). Dashed line, *y* = *x*. Pearson *r* = 0.96 (95% CI 0.95–0.97), *p* = 1×10^−95^; Spearman ρ = 0.94 (95% CI 0.91-0.96), *p* = 2×10^−82^. **d**,**e**, Example peaks where the driver variant creates a CTCF motif (**d**; chr2:130,366,088–130,366,267) or disrupts an ETS motif (**e**; chr12:9,266,380–9,266,604; CHM13 coordinates). Top, Multiple Sequence Alignment (MSA) of 78 HPRC haplotypes (driver-variant haplotypes in red), alignment coloring non-consensus bases (A, green; C, blue; G, orange; T, red; deletion, dark grey) and heat map of FIRE percentage. Middle, per-base percentage of reads with FIRE or a transcription factor (TF)-sized (20–60 bp) footprint around the driver variant in HPRC LCLs (reads matching the exact driver or non-driver haplotype: d, 76 reads from 9 individuals and 143 reads from 15 individuals; e, 155 reads from 17 individuals and 55 reads from 7 individuals) and on plasmids (four alleles; d, 493-685 and e, 209-352 reads per allele; icons as in **a**). Dotted vertical lines, variants; grey band, motif; dotted horizontal lines, plasmid background FIRE. Bottom, JASPAR motif logos (CTCF, MA0139.2; ELK4, MA0076.3) above natural-allele sequences (driver variant boxed).

We classified a driver peak as informative if at least one natural allele was accessible on the plasmid, yielding 718 informative peaks (33%) and 1,461 uninformative peaks that were closed on both alleles (**Fig. 4a**). Of note, whereas the driver variants were derived from lymphoblastoid cell line (LCL) Fiber-seq data, plasmid Fiber-seq was performed in HEK293T cells, raising the possibility that the inability of these 1,461 peaks to show accessibility on the plasmid derives from differences in the trans-activating environment of HEK293T cells. To evaluate this, we compared the plasmid and HEK293T genomic Fiber-seq data at 386 peaks (134 informative and 252 non-informative) carrying matching sequence on both alleles in each dataset. Only 6% of the non-informative peaks overlapped an accessible chromatin element in the HEK293T genome, compared with 62% of the informative peaks, indicating that differences in the trans environment between HEK293T cells and LCLs set an upper bound on the ability of this plasmid Fiber-seq experiment to validate this set of driver variants **(Supplementary Fig. 4b-e).**

For these 718 informative peaks, we next quantified the difference in chromatin accessibility between the two natural alleles on the plasmid (ΔFIRE) and compared it with the corresponding chromatin difference in the nuclear genome, both in the LCLs and, where present, in HEK293T cells. ΔFIRE in the plasmid and genomic contexts correlated strongly (LCL genomic, Spearman ρ = 0.82, 95% CI 0.80–0.84, n = 718; HEK293T genomic, ρ = 0.90, 95% CI 0.86–0.93, n = 134; **Fig. 4b**, **Supplementary Fig. 4d,f**), with 476 peaks differing significantly between natural alleles on the plasmid (250 higher and 226 lower on the driver haplotype; two-sided Fisher’s exact test, p < 0.05) and 469 of these (98.5%) matching the LCL genomic direction. Restricting to the 546 informative peaks whose haplotypes differ only at the driver variant, 349 differed significantly on the plasmid and 345 of these (99%) matched the genomic direction, establishing that at these sites the driver variant alone is sufficient to produce the allelic difference in chromatin accessibility observed within the genomic context.

At 172 informative peaks, the haplotypes differ at variants other than the driver variant, enabling us to determine whether the driver variant was both necessary and sufficient to produce the observed chromatin signal. To address this, we used the synthetic alleles to isolate the effect of the driver variant from that of the background haplotype (**Fig. 4c**). At the 170 such peaks with sufficient synthetic-allele coverage, removing the driver variant from the driver haplotype and adding it to the non-driver haplotype reproduced the chromatin accessibility of the native allele nearly identically (Pearson r = 0.96; 95% CI 0.95–0.97), demonstrating that the driver variant is both necessary and sufficient for the accessibility difference, irrespective of the haplotype on which it resides.

Finally, we evaluated haplotype-mediated effects on chromatin by holding the driver variant constant while swapping the haplotype background. Background effects were modest overall, altering accessibility by a median of 3 percentage points and reaching significance at only 36 peaks (21%). In contrast, the driver variant altered accessibility by a median of 13 percentage points and reached significance at 111 peaks (65%) (**Supplementary Fig. 4f,g**). At 23 of the 36 peaks with a background effect, the nominated driver variant does not appear to be the main causal variant: swapping it changed accessibility by a median of 2%, whereas swapping the background changed it by 15%. At 18 of these 23 peaks, a background variant creates or destroys a TF motif with a matching change in TF footprint occupancy, nominating the likely causal variant. This implies a false-positive rate of ∼14% for driver nomination at peaks whose haplotypes differ at multiple variants (23 of 170). For 5 of the remaining 13 peaks, the haplotype effect was driven by a background variant altering a second TF site, as at the XL9 insulator described below. Overall, at 134 of the 170 peaks (79%), swapping the haplotype background had no detectable effect, indicating that the vast majority of driver variants act autonomously, altering local chromatin independently of the other variants that immediately surround them on the same haplotype.

### Protein occupancy rather than motif prediction reveals how driver variants act

Beyond accessibility, Fiber-seq can also resolve the short protein footprints within an accessible element that underlie the overall chromatin signal, thereby identifying the TF binding sites likely to mediate a driver variant’s effect. We therefore paired motif prediction with footprint measurement, scanning both natural alleles for motifs created or destroyed by each driver variant using FIMO and quantifying TF-sized footprint occupancy over those motifs using FiberHMM (Methods). Of the 476 peaks whose two alleles differed significantly in accessibility on the plasmid, the driver variant altered at least one TF motif at 439 peaks (92%) and significantly changed TF-sized footprint occupancy at 384 of these (87.5%; two-sided Fisher’s exact test, q < 0.05). At one such element (**Fig. 4d**), the driver variant is a single-guanine deletion, present on 31 of 78 haplotypes, that creates a CTCF motif. Haplotypes carrying the variant showed higher chromatin accessibility (72% versus 2% of reads) and higher footprint occupancy over the motif (62% versus 0%) in the LCL Fiber-seq data, and the same effect was reproduced on the plasmid, where the footprint appeared only on alleles carrying the driver variant, whether natural or synthetic. More generally, footprint occupancy and accessibility both increased at all 102 peaks where the driver variant created a CTCF motif, and both decreased at 96 of the 98 peaks where it disrupted one (**Supplementary Fig. 4h**). Plasmid Fiber-seq also resolved occupancy by other factors, as at a second element (**Fig. 4e**) where an A-to-G substitution disrupts the core of an ETS motif, lowering chromatin accessibility (28% versus 85% of reads) and footprint occupancy over the motif (2% versus 4%) in the LCL Fiber-seq data, with the same effect reproduced on the plasmid. However, for non-CTCF factors sequence-based motif predictions were far less informative (**Supplementary Fig. 4i)**. TF-sized footprint occupancy over the driver variant changed significantly at 185 peaks (77%), always with higher occupancy on the more accessible allele, suggesting that most of these variants act by altering TF binding. However, gain or loss of the most strongly altered motif matched the direction of the accessibility change at only 117 peaks (49%), no better than expected by chance (two-sided binomial test, *p* = 0.80). Because motif scanning typically nominates multiple candidate motifs at a given site (median = 4 altered motifs per driver variant, interquartile range 4-9), the causal motif may correspond to a weaker predicted motif change rather than the strongest one, making it difficult to confidently assign candidate TFs from sequence alone. Sequence motifs alone are therefore unreliable proxies for how driver variants alter chromatin, whereas pairing footprint occupancy with motif scanning identifies which predicted motif a variant acts through.

### Genetic drivers of haplotype-selective accessibility concentrate in the MHC

Having established that driver variants are sufficient to alter chromatin, we next asked whether they are concentrated at particular loci within the genome. Genome-wide, driver variants were significantly enriched within two regions, the major histocompatibility complex (MHC) on chromosome 6 and a segmentally duplicated region on chromosome 19 (Benjamini–Hochberg FDR = 0.011 and 1.2×10^−5^, respectively, Methods; **Fig. 5a**). The MHC harbors more disease associations and greater sequence and structural diversity than any other region of the human genome^10,26^, yet this diversity is predominantly understood to act by altering coding sequence. The same diversity made the MHC one of the first loci for which a graph-based reference was built in place of a single linear sequence^27^. However, identifying functional non-coding variation has remained challenging as short reads cannot be confidently placed across divergent MHC haplotypes and extensive linkage disequilibrium (LD) has confounded attempts to separate the effects of non-coding variants from those of the coding variants they travel with. Our haplotype-resolved chromatin maps, built on donor-specific assemblies, remove both constraints, and we therefore asked whether MHC diversity alters chromatin accessibility as well as protein sequence.

**Figure 5.**
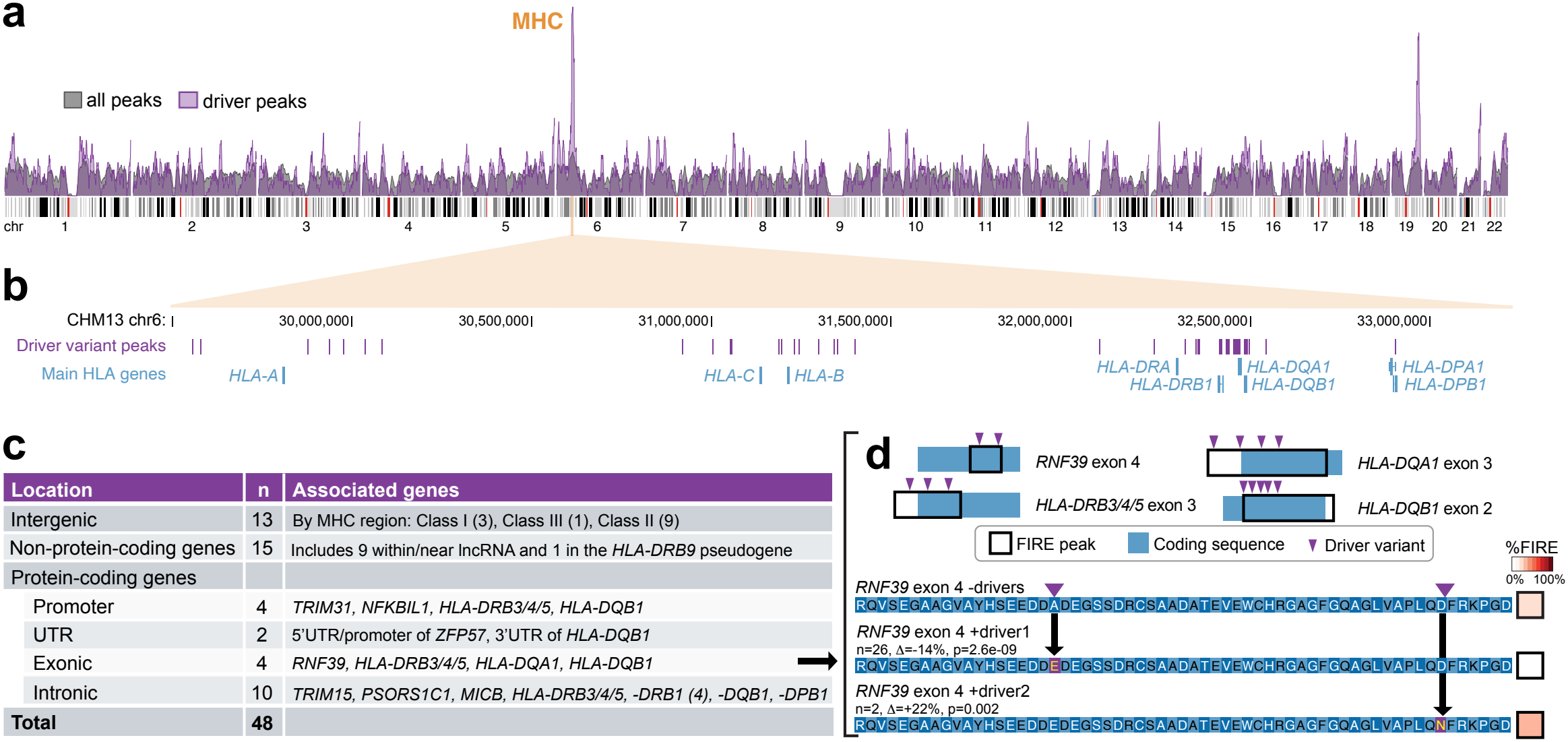
Driver variants are enriched in the major histocompatibility complex (MHC) region and many fall within genes. **a, C**hromosome ideogram showing the number of all consensus FIRE peaks (gray) and driver peaks (red) along the CHM13 genome. The largest enrichment of driver peaks occurs at the MHC region on chromosome 6 (see Methods for statistical methods). **b,** Enlargement of the 3.8 Mb MHC region (*GABBR1* through *KIFC1*)^28^ showing the location of the driver peaks in relationship to the main class I and II human leukocyte antigen (HLA) genes in the CHM13 coordinate system. **c**, Table showing the location of each of the 48 driver peaks relative to annotated genes. For *HLA-DRB3/4/5*, each haplotype contains only one of the three homologs, and given their significant sequence similarity, they were treated as matching regions in the pangenome graph. Peaks are quantified in whichever homolog is present. **d**, The 4 exonic driver peaks (black box) and their driver variants (orange arrowheads) in relation to the coding sequence (blue). Interestingly, driver peaks falling within exons alter both chromatin accessibility and amino acid sequence. *RNF39* is shown as an example; with two driver variants changing both amino acid sequence (p.Ala236Glu and p.Asp200Asn) and chromatin accessibility (%FIRE). Additional details on the location and identity of the driver variants can be found in Supplementary Table 1.

We identified 48 peaks containing driver variants across the 3.8 Mb MHC region (defined as *GABBR1* to *KIFC1*)^28^, many of them clustered within the densely packed class II region (**Fig. 5b,c, Supplementary Table 1**). Thirteen driver variants fell within intergenic sequence, including several within annotated super-enhancer clusters such as DR/DQ and XL9^29^, and four fell within the promoters of protein-coding genes (*TRIM31*, *NFKBIL1*, *HLA-DRB3/4/5,* and *HLA-DQB1*). Notably, 29 driver peaks fell within a transcribed sequence: thirteen within non-protein-coding genes (including seven in lncRNA and one in the *HLA-DRB9* pseudogene), two within an untranslated region of a coding gene, ten in an intron, and four within a coding exon. An additional two fell into promoter regions of lncRNA. Within the four exonic peaks, nine of sixteen driver variants also altered an amino acid (**Fig. 5d, Supplementary Table 1**), consistent with their role as dual-use codons^30^. This included driver variants within the hypervariable exons 2 and 3 of *HLA-DQA1* and *HLA-DQB1* that encode the peptide-binding groove. Together, these findings indicate that genetic diversity within the MHC acts both by altering coding sequence and by altering gene regulation, in some cases through the very same variant.

### Distinct variants set and tune occupancy at the XL9 insulator

Driver variants were most dense within the ∼850 kb HLA class II region, which encodes the alpha and beta subunits of the DR, DQ and DP molecules expressed by professional antigen-presenting cells. This region contained 26 driver elements, among them both the XL9 insulator and the DR/DQ super-enhancer situated between *HLA-DRB1* and *HLA-DQA1* (**Fig. 6a, Supplementary Table 1**). Ten CTCF-bound insulator elements have been described within the class II locus, and CTCF occupancy across them is required for class II expression, with cohesin stabilizing the resulting interactions. XL9 is one of these elements. It has potent enhancer-blocking activity in a plasmid reporter assay and engages in long-range chromatin loops with the promoters of *HLA-DRB1* and *HLA-DQA1* at the endogenous locus, where depleting CTCF reduces expression of both genes. XL9 harbored 21 distinct variants across the 78 haplotypes, of which rs9271562 (G/A) was nominated as a driver because it was the only variant shared across two independent clades with reduced chromatin accessibility at this element (**Fig. 6b**). Protein footprinting resolved two adjacent occupancy events on haplotypes carrying the rs9271562 G allele (**Fig. 6c**), one spanning rs9271562 itself within a predicted CTCF binding element and a second immediately downstream that spanned a putative nuclear factor I (NFI) binding element harboring four variants of its own. Haplotypes carrying the A allele lacked occupancy at both elements in HPRC LCLs.

**Figure 6.**
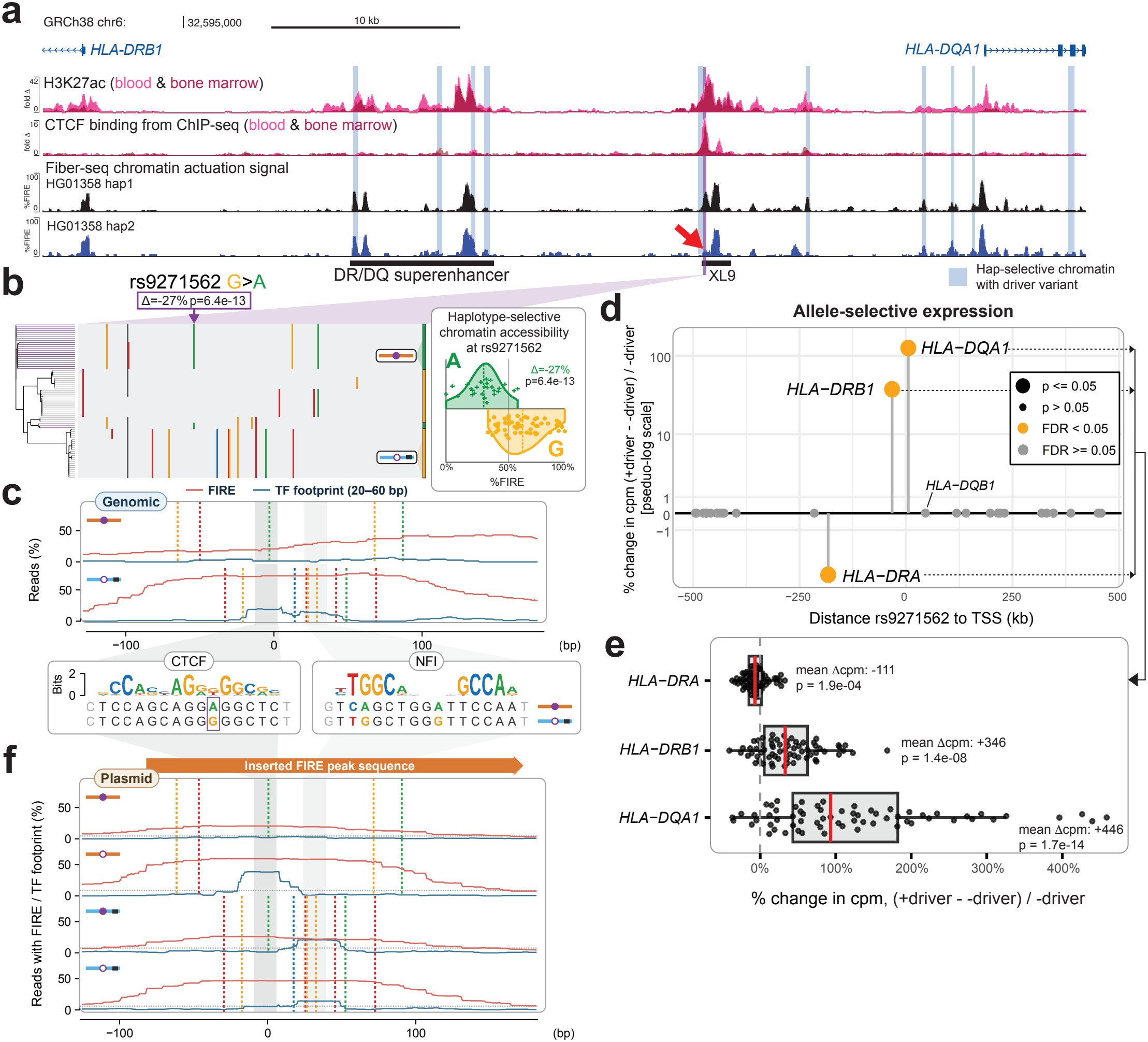
Genetic variants within the XL9 regulatory element modulate MHC class II gene regulatory patterns. **a,** UCSC tracks (GRCh38) spanning *HLA-DRB1* to *HLA-DQA1*. Driver peaks are highlighted (light blue), including XL9 (purple). ENCODE ChIP data (pink = blood, maroon = bone marrow) shows histone acetylation and CTCF binding. Fiber-seq pileups for HG01358 show haplotype-selective chromatin accessibility, with loss of the driver peak in haplotype 2 (red arrow). **b,** Phylogenetic tree and sequence alignment (n = 78 haplotypes) show decreased chromatin accessibility in two separate clades sharing a G>A variant (rs9271562). Inset: summary statistics for haplotypes with the driver variant (green) vs. others (gold), from two-sided *t*-test of the variant’s coefficient in a coverage-weighted joint linear regression of % FIRE (uncorrected). Representative clades for footprinting analysis are highlighted. **c,** Footprinting of HPRC LCLs (Methods, top n = 67 and bottom n = 91 reads) shows % reads with FIRE (red) and transcription factor footprints (blue). Colored lines mark other variants. The driver variant (purple) disrupts a CTCF binding motif (dark gray highlight); a neighboring NFI motif (light gray highlight) is unaffected. **d,** Three genes within 500 kb of XL9 show allele-selective expression in rs9271562 heterozygotes (n=65). Non-significant genes are grey; significant genes (p<0.05, FDR<0.05 by two-sided paired *t*-tests with Benjamini-Hochberg correction) are plotted by degree of allele selectivity. **e,** Allele-selective expression of *HLA-DRA*, *HLA-DRB1* and *HLA-DQA1* are shown per sample for all 65 heterozygotes, as % change in counts per million (cpm); box 25-75%tile, line = median, whiskers = up to 1.5x interquartile range. Statistics are from **d**. **f,** The XL9 peak sequence was inserted into plasmids with and without the driver G>A variant. Footprinting data shows rs9271562-G is necessary and sufficient for CTCF binding (2^nd^ vs 3^rd^ panel), while other variants alter binding frequency (2nd vs 4^th^ panel). Reads per panel: n = 254, n = 197, n = 220, n = 275.

To examine the association of rs9271562 with HLA gene expression, we examined haplotype-selective expression within 500 kb of the variant. Individuals heterozygous for rs9271562 showed reduced expression of *HLA-DRA* and increased expression of *HLA-DRB1* and *HLA-DQA1* from the A haplotype relative to the G haplotype, with no significant difference for *HLA-DQB1* (**Fig. 6d,e, Supplementary Fig. 5a**). The absence of an effect at *HLA-DQB1* is consistent with XL9 contacting only the two genes it lies between, while the reduced expression of *HLA-DRA* potentially extends its regulatory reach beyond the genes previously reported^29^. The increase at *HLA-DRB1* and *HLA-DQA1* runs opposite to the reduction reported upon global CTCF depletion^31^, likely because depleting CTCF removes occupancy from all class II insulators and collapses the architecture of the locus. Both the footprint and the expression differences, however, were measured between haplotypes differing at many positions within a region of extensive LD, and neither can be attributed to rs9271562 rather than to the variants it travels with without further perturbation.

To determine whether rs9271562 accounts for the loss of either footprint, we generated synthetic alleles of both haplotypes using plasmid Fiber-seq. Both native haplotypes largely reproduced their endogenous occupancy states, with neither element occupied on the A haplotype and both elements moderately occupied on the G haplotype, establishing that plasmid Fiber-seq recapitulates the architecture of this element. Reverting rs9271562 to the G allele on the A haplotype restored a strong footprint over the CTCF element while the NFI element remained unoccupied. Conversely, introducing the A allele onto the G haplotype abolished the footprint overlapping the CTCF element while leaving the footprint at the NFI element unchanged (**Fig. 6f**). rs9271562 is therefore necessary and sufficient to determine occupancy at the CTCF element on either haplotype background, whereas occupancy of the NFI element is independent of the driver variant and is specified by other variants within the haplotype, most likely one or more of the four variants within the NFI element itself.

These results further showed that occupancy at the two elements within XL9 is not independent. On the native G haplotype, footprints at the CTCF and NFI elements co-occurred across individual molecules more often than expected if each were occupied independently (Fisher’s exact test, OR 3.1, *p* = 0.02), frequently forming a joint footprint covering both elements, indicating that the two sites are likely cooperatively occupied (**Supplementary Fig. 5b,c**). Across these 78 haplotypes alone, the rs9271562 G allele was present within six genetically distinct configurations of the XL9 element, including three that differed in the sequence within the footprint overlapping the NFI element. XL9 is therefore not a site at which one causal variant acts against an otherwise inert background. rs9271562 determined whether the CTCF element could be occupied at all, while adjacent variants determined occupancy at the NFI element, and the two sites were occupied cooperatively on haplotypes where both could be bound. These variants contributed non-additively, with each effect depending on the others present on the same haplotype. With 21 variants segregating within a few hundred base pairs, the chromatin output of XL9 cannot be predicted from any variant considered on its own. Only haplotype-resolved single-molecule measurement can expose interactions of this kind, and the exceptional sequence diversity of the MHC should make them more common here than elsewhere in the genome.

### A retroviral insertion creates a class II insulator absent from the reference

Structural variation within the MHC is a known determinant of disease risk, with structurally diverse alleles of the complement component 4 (C4) genes altering their expression and conferring schizophrenia and autoimmune disease risk in proportion to that effect^32,33^. We therefore asked whether the non-reference peaks exposed by our pangenome approach identify structural variation that alters gene regulation elsewhere within the MHC. The MHC region was significantly enriched for non-reference consensus peaks that were present in at least 5 of the 78 haplotypes (15.7-fold enrichment; one-sided exact binomial test, *p* = 6.4×10^−56^), with 68 distributed across the region (**Supplementary Fig. 6a**). For all but two of these 68, the non-reference sequence formed an accessible element in only a subset of the haplotypes carrying it, indicating that accessibility at these loci depends on more than the presence of the sequence itself (**Supplementary Fig. 6b**). The two exceptions were accessible on every haplotype carrying the underlying sequence, and one of these fell within a one kilobase insertion 1.3 kb upstream of *HLA-DQB1* (**Fig. 7a**). This insertion is absent from both the primary GRCh38 and CHM13 assemblies, and across the HPRC haplotypes was present exclusively on HLA-DQB1*03:02, *03:03, *04:01 and *04:02 haplotypes, with an allele frequency of 0.13 to 0.32 across genetic ancestry groups within All of Us (**Fig. 7b, Supplementary Fig. 6c**). Based on sequence identity, the insertion is a solitary endogenous retroviral long terminal repeat (LTR) of the HERV-K13 family, described previously as DQ-LTR13^34–36^. There are three LTRs in this interval **(Supplementary Fig. 6d),** which were reported more than two decades ago together with the observation that their conserved internal sequences might confer distinct regulatory properties on the flanking class II genes^36^. That proposal has gone untested, in part because the element is absent from the reference against which chromatin has conventionally been measured.

**Figure 7.**
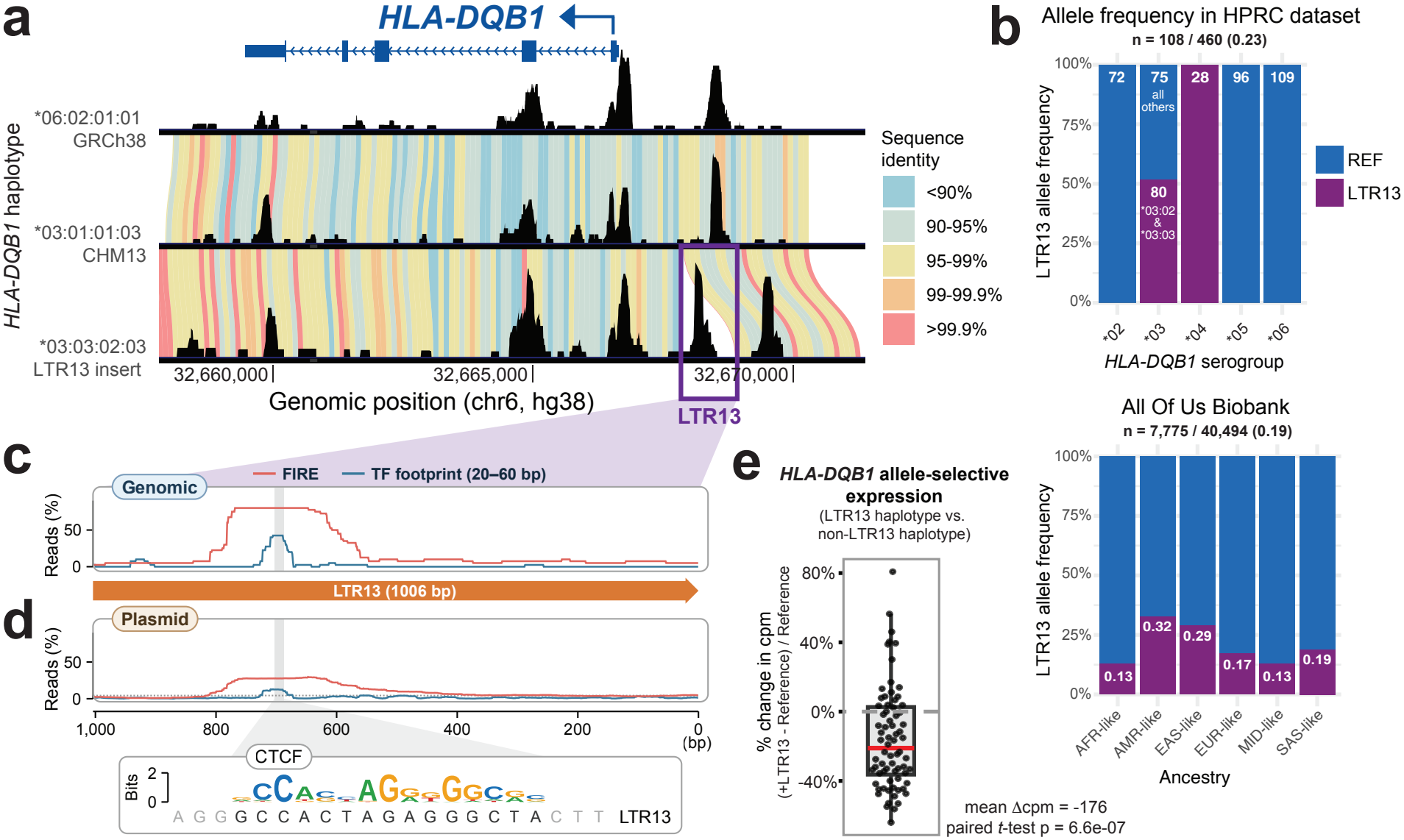
A non-reference LTR13 insertion alters *HLA-DQB1* gene regulation. **a,** Sequence alignments of *HLA-DQB1* and its proximal regulatory elements using SVbyEye^39^. HPRC data is shown for two haplotypes chosen to represent the alleles present in the GRCh38 and CHM13 reference sequences (*HLA-DQB1*06:02:01:01* from HG02135#1 and \**03:01:01:03* from HG00621#2) as well as one additional haplotype that contains the LTR13 insertion (H*LA-DQB1*03:03:02:03*, from HG02132#1). Fiber-seq pileup data is overlaid showing chromatin accessibility. **b,** Quantification of the allele frequency of the LTR13 insertion, by *HLA-DQB1* serogroup from the HPRC dataset (n=230 individuals, 460 alleles, detected by donor-specific sequence alignment), and by inferred superpopulation ancestry from a selection of the AllOfUs Biobank (n=20,247 individuals, detected by mapping to GRCh38 alt contigs, see Methods and Supplementary Fig. 6c). In the HPRC dataset, it is exclusively present in the *HLA-DQB1*03:02, *03:03, *04:01, and *04:02* haplotypes at a total allele frequency of 23.48%. **c,** Representative transcription factor footprinting (blue) in LCLs corresponding to the FIRE peak (red) and overlapping a predicted CTCF binding motif; n=40 reads in an LTR13 homozygote (HG01928). **d,** Insertion of the ∼1kb LTR13 sequence into a plasmid confirms transcription factor binding at this motif, n=1424 reads. **e,** The presence of LTR13 is associated with decreased expression from the LTR13-containing allele in n=72 heterozygous individuals, with x-axis denoting the % change in counts per million (cpm), box 25-75%tile, line median, whiskers up to 1.5x interquartile range. Mean delta cpm is also displayed, along with p value from a two-sided paired *t*-test.

Of the three LTRs located upstream of *HLA-DQB1*, only LTR13 harbored a site of chromatin accessibility in these LCLs, with the other two LTRs remaining epigenetically silent (**Supplementary Fig. 6d**). Within LTR13, Fiber-seq revealed a single strong footprint that precisely overlapped a predicted CTCF binding element (**Fig. 7c**), suggesting that this insertion creates a CTCF element immediately upstream of *HLA-DQB1*. Using plasmid Fiber-seq, we found that LTR13 formed an accessible chromatin element with focal protein occupancy directly overlying that predicted CTCF binding element (**Fig. 7d**), demonstrating that the LTR13 sequence is sufficient to create this element independently of its native genomic context. Comparison of *HLA-DQB1* expression between haplotypes in 72 individuals heterozygous for the insertion revealed an average 21% reduction in expression from the LTR13-containing haplotype (*p* = 6.6×10^−7^, paired *t*-test, **Fig. 7e**). This is consistent with a role for the element in modulating *HLA-DQB1* expression along the HLA-DQB1*03:02, *03:03, *04:01 and *04:02 haplotypes. However, given the extreme degree of LD within these haplotypes, the variants they carry are seldom, if ever, inherited apart, limiting the power of population-based analyses to resolve how any individual variant contributes to expression. The Fiber-seq data nonetheless illuminate which variants along these haplotypes alter the chromatin overlying them, highlighting the sequences that likely mediate these expression effects without requiring the variant to be observed in isolation. LTR13 is one such variant, forming an accessible element in LCLs on every haplotype that carries it. Because it is absent from the primary reference, elements like it remain invisible to disease association studies unless mapping is performed against donor-specific assemblies.

## Discussion

We present a framework for resolving the genetic drivers of chromatin variation across the human pangenome, pairing measurements from each donor’s own diploid assembly with high-throughput experimental tests of how thousands of alleles alter chromatin architecture. Because we identify every accessible chromatin element within its native diploid assembly and retain them in a pangenome graph, no locus is excluded. Applying this across 78 haplotypes from LCLs, we find that 9.0% of accessible regulatory elements fall within sequence absent from GRCh38, a fraction that still rises with each haplotype added. Structural variation is the leading genetic contributor to haplotype-selective accessibility, accounting for more differentially accessible elements than all single-nucleotide and small indel variation combined. When single-nucleotide variants do alter chromatin, they largely do so independently of the haplotype on which they sit, often by disrupting or creating transcription factor binding sites. Within the MHC, non-coding and coding variation modulates the expression of HLA genes in immune cells, in some cases through cooperative interactions between adjacent binding sites in a single regulatory element. Each of these findings depends on resolving chromatin by haplotype along complete diploid assemblies, since both haplotype-selective and structural effects are largely lost when short reads are mapped to a common haploid reference.

We also present a high-throughput implementation of plasmid Fiber-seq to resolve non-coding variant effects, retaining information that massively parallel reporter assays discard. Such assays test thousands of sequences at once but reduce regulatory function to a single number, how well a sequence drives a minimal promoter, averaged over every molecule in the pool, so a variant that reshapes chromatin without altering transcription of a minimal promoter registers nothing. Reading chromatin along individual plasmid molecules instead measures the same phenotype measured in the genome, and we show that it can recapitulate the epigenetic landscape faithfully. It also identifies which of the many motifs predicted at a site a variant actually works through, and it separates neighboring footprints that can respond to different variants. Although plasmid Fiber-seq is best performed in a cell type closely matched to the genomic data it is compared against, we find that allelic effects at elements active in both contexts are faithfully reported even across disparate cell types. For the phenotype it reports, plasmid Fiber-seq does what CRISPR editing of an endogenous locus followed by a chromatin assay does, but across thousands of alleles in a single reaction instead of one variant at a time. Because these constructs accommodate kilobase-scale inserts rather than short oligonucleotides, extended haplotypes can be assayed rather than single variants in isolation, bringing complex haplotype-level effects of the kind we describe at XL9 within reach at scale.

Pairing a pangenome with Fiber-seq and long-read transcript sequencing resolves not only how the genome varies across the human population, but also how that variation alters genome function, as the MHC locus illustrates. Due to extensive linkage disequilibrium across this locus, multiple cCREs, including non-reference elements, co-occur on a single haplotype, confounding attempts to prioritize which are functional by association against a haploid reference. Measuring chromatin and transcripts directly within each haplotype circumvents this, and we find that non-coding variation at XL9 and the LTR13 insertion alters chromatin at MHC cCREs and is associated with altered expression of surrounding HLA genes, while coding variation within *HLA-DQA1* and *HLA-DQB1* alters both the peptide-binding groove and the chromatin overlying it.

We anticipate that the approach presented in this manuscript will permit the systematic annotation of variants that alter HLA gene regulation. Current practice stops short of this, as most HLA disease associations are resolved at two-field resolution, which captures the amino acid sequence alone, while the fields recording synonymous and non-coding differences are assigned descriptively and are often neither resolved nor reported^37^. Incorporating the driver variants and non-reference regulatory elements identified here into disease association studies would add information beyond what SNP array genotypes and HLA allele calls provide, spanning proximal sequence and structural variants linked to specific HLA alleles, distal intergenic variants that act on several genes at once, and variants within sequence absent from the conventional reference. HLA expression levels contribute to susceptibility and outcome across many human diseases and are relevant to donor selection in transplantation^38^, so the sequences that set those levels are likely worth annotating alongside the coding sequence. Our framework indicates which non-coding sequences and variants belong in that accounting. As all measurements here derive from lymphoblastoid cell lines (EBV-immortalized B cells), which natively express both MHC class I and II, our findings are likely applicable to many disease-relevant cell types. However, creating a truly comprehensive annotation of driver variants affecting HLA disease associations requires broader profiling of immune cell types and activation states, using complete genomes together with long-read epigenomic and transcriptomic measurement.

More broadly, applying this approach across diverse genomes and cell types will recover functional non-coding variation that has so far been inaccessible, both because the sequence carrying it has been absent from linear haploid references and because its effects have been averaged across haplotypes or mis-mapped. These measurements should also matter for sequence-to-function models, which are trained on data aligned to a single reference and have therefore never seen the sequence we describe. Predicting what a variant does will require training and testing on the genomes people actually carry.

## Methods

### Fiber-seq samples

We analyzed Fiber-seq data collected from 39 NHGRI Sample Repository for Human Genetics Research lymphoblastoid cell lines with phased genome assemblies (78 haplotypes)^11^: 38 HPRC assemblies plus the HG002 Q100 assembly (v1.1). Of the 38 HPRC samples, 20 were sequenced on PacBio and 23 on Oxford Nanopore (ONT). We used the 5 samples sequenced on both platforms to compare FIRE actuation between platforms, then kept only their PacBio data in downstream analysis to avoid counting any haplotype twice. HG002 was sequenced on PacBio. This gave 21 samples with PacBio data and 18 with ONT data.

### Read phasing and FIRE processing

We mapped and phased reads with DSA-phasing (https://github.com/vollgerlab/DSA-phasing). Each individual’s Fiber-seq reads were aligned to its own diploid assembly (HPRC assembly or HG002 v1.1) with minimap2 (v2.29; -x lr:hq, no secondary alignments), and each read was assigned to the haplotype of the assembly contig it aligned to. For ONT data, we called m6A with modkit (v0.5.0; call-mods), discarding the lowest-confidence 10% of modification calls (-p 0.1), and then identified nucleosomes with fibertools (v0.7.1; ft add-nucleosomes). We then ran the FIRE pipeline (v0.1.3) on each haplotype to identify Fiber-seq inferred regulatory elements (FIREs) on each read, call chromatin accessibility peaks, and measure the fraction of fibers with a FIRE at each peak (https://github.com/fiberseq/FIRE).

### Generating the consensus peak table and associated metadata

*bonFIRE* (https://github.com/fiberseq/bonFIRE) takes as input FIRE peaks called on individual samples, across multiple assembly contexts, and uses a pangenome-based framework to combine these outputs into a single table, where chromatin accessibility across all samples is reported at a set of homology-derived consensus peaks, facilitating straightforward comparative analysis of natively measured chromatin. It makes use of several tools (minigraph cactus version 3.1.4, vg toolkit version 1.76.1, fibertools 0.14.0.) The pangenome graph is generated with minigraph cactus^42^, with CHM13 as reference (chm13v2.0_maskedY.fa.gz, https://github.com/marbl/CHM13). The full (rather than clipped) version of the graph was generated and --filter 0 was used. --noSplit was not used, and thus the graph was generated by chromosome. The outputs of FIRE (described in section Read phasing and FIRE processing) were used as input to *bonFIRE*, with only those peaks retained which were called on a contig assigned to a donor-specific assembly haplotype. Rather than transferring individual peaks between assemblies, nearby peaks are tethered together into mock reads 1kb in length (config.yaml param ft_param: 1000; see pg-inject in fibertools), and the read is transferred as a whole to facilitate more accurate liftover before extracting peaks via ft pg-inject --extract. A peak whose length changes by more than 100% (config.yaml: Peak_length_change_param=1) after surjection onto a new assembly is considered untransferred to that assembly, as a large size change suggests novel regulatory capacity. A provided haploid main reference (in this case CHM13) is always the first assembly onto which peaks are lifted; the assembly haplotype associated with the most unlifted peaks after this transfer is chosen as the next target for liftover, until all peaks have been lifted to an assembly. Consensus peaks are then called at all regions where at least one peak was transferred, using the median start and end coordinates of all transferred peaks (fibertools mock-fire followed by call-peaks (--min-fire-coverage 1 --min-fire-frac 0.01)). Two consensus peaks can overlap via this approach if multiple local maxima exist within a region of overlapping peaks, in a manner analogous to FIRE peak calling from single fiber-seq reads^16^. Consensus peak regions are then transferred together to each native assembly (tethering nearby peaks for more accurate transfer position as before, and subsequent extraction of the peak in the new assembly space), such that each consensus peak region becomes associated with an interval in native assembly space. The FIRE element pileup generated during the original FIRE run in DSA space (*.pileup.bed.gz) is used to determine the maximum actuation at each interval. Specifically, the row with the highest FIRE score is returned (see https://fiberseq.github.io/fire/methods/aggregation.html), with tie breakers fire_coverage/coverage, then fire_coverage, then coverage. A peak call requires a minimum coverage of 10 and a minimum actuation (FIRE coverage/total coverage) of 0.2. Consensus peaks which are not called a peak in any samples using these parameters are excluded from further analysis.

All PacBio and ONT (including overlapping samples) were included in the initial *bonFIRE* run and thus contributed to the set of consensus peaks called. Overlapping samples were used for sequencing platform comparison described in **Comparison of PacBio and ONT Fiber-seq** below, and then all ONT sets with an overlapping PacBio sample were excluded from further analysis. If a consensus peak was only called a peak in an excluded sample, it was removed from the downstream analysis as well.

As part of the pipeline, non-reference peaks are ordered relative to reference peaks based on their relative position in their anchor assembly. Because of structural differences between assemblies, this placement may not be entirely accurate in another assembly context. Additionally, because not all reference peaks can be lifted to all native assemblies, the placement of non-reference peaks relative to each other in regions with structural dissimilarities may not always be informative. Non-reference peaks called in different anchor assemblies but which share common neighboring reference peaks, are ordered by anchor assembly, and then their position within that anchor assembly. These represent stretches of unaligned sequence across the anchor assemblies, and the relative order of non-reference peaks in different anchor assemblies is uninformative. Consensus peaks existing on contigs which do not align at all to the CHM13 assembly are not assigned a reference chromosome or position. The pipeline returns additional metadata, including each consensus peak’s position on GRCh38 as well as each native assembly and the underlying sequence on each assembly, facilitating the analysis of genetic drivers of chromatin accessibility.

### GWAS risk allele enrichment

We used the PICS2 GWAS Catalog (2024-09-20 release) to test for enrichment of GWAS variants within consensus FIRE peaks per haplotype. We used the phased genotypes for the 39 Fiber-seq individuals from the HPRC release 2 Minigraph-Cactus GRCh38 VCF (v2.0) and intersected with the GWAS catalog to obtain a haplotype-specific set of GWAS variants for each haplotype. Then, for each haplotype, we counted the number of GWAS variants per base pair of FIRE peaks relative to the same peaks randomly shuffled 10 times across GRCh38, excluding the original peak positions.

### Comparison of PacBio and ONT Fiber-seq

For the five individuals sequenced on both platforms, we compared actuation at each consensus peak that was called a peak in that individual on at least one platform. We summed FIRE and total fiber counts across both haplotypes, filtered for peaks with at least 30 fibers on each platform, and computed the Pearson correlation of actuation per individual.

### Evaluating consensus peak association with functional annotations

ENCODE4^43^ was used to evaluate whether consensus peaks that can transfer to GRCh38 overlap with known cCREs. We used HPRC2 assembly annotations of segmental duplications, CAT gene annotations, and repetitive element annotations via Repeatmasker, available here: https://github.com/human-pangenomics/hprc_intermediate_assembly/tree/main/data_tables/annotation. For overlapping peaks with gene annotations, a promoter was defined as the genomic region 1kb upstream to

100bp downstream of the TSS. All genes in the CAT annotation files were used regardless of their functional designations. To calculate distance to the nearest gene, ‘bedtools closest’ was used.

### Identification of haplotype-selective chromatin accessibility (HSCA)

Within each individual, we compared percent actuation between the two haplotypes at every autosomal consensus peak. We considered a peak called on a haplotype if it had at least 4 fibers with FIRE elements and the peak’s overall percent actuation was at least 20%. First, we identified HSCA-SV peaks: peaks called on one haplotype whose consensus interval could not be projected through the pangenome graph onto the other haplotype’s assembly. For every other peak, we required at least 10 fibers on each haplotype. Peaks below this were called untestable and left out of the denominator. We compared FIRE-containing and FIRE-lacking fibers between the two haplotypes with a two-sided Fisher’s exact test. We classified a peak as HSCA when the nominal p-value was ≤ 0.05 and actuation differed by at least 25 percent. A peak was HSCA-var if the sequences between the two haplotypes differed and HSCA-noVar otherwise. Testable peaks that were not HSCA were called shared. For each haplotype, we report each class as a fraction of the testable peaks called on that haplotype.

### Identification of driver variants

For each FIRE peak, we aligned the regulatory element and its flanking sequence (±250 bp) across all HPRC haplotype assemblies with Fiber-seq (MAFFT^53^) and built a maximum-likelihood phylogeny (IQ-TREE^54^, with indels coded as binary characters). We then used a Bayesian phylogenetic mixed model (MCMCglmm) to estimate the heritability (H²) of FIRE actuation along each tree, which separates peaks whose accessibility tracks the underlying sequence from those that vary independently of it. A peak was called heritable if the 95% highest posterior density interval was well constrained (width ≤0.5) and was greater than 0.1. Within heritable peaks, we tested every variable site carried by at least two haplotypes on each allele. We used forward selection in a coverage-weighted linear regression of actuation, adding sites one at a time as long as each new site explained at least 5% additional variance at p-value ≤ 0.05. We call the selected sites driver variants. We then fit a final joint model containing all selected drivers and report each driver’s effect size (β) and *p*-value from that model. The pipeline is available at https://github.com/vollgerlab/phylo-FIRE. Driver-variant enrichment was tested in sliding windows of n = 200 consecutive tested HSCA peaks (385 windows, step 50 peaks) against the genome-wide rate (3,224 of 23,018 tested peaks), using a one-sided binomial test with Benjamini–Hochberg correction across windows. MHC, FDR = 0.011 (48 of 200 peaks); chromosome 19, FDR = 1.2e-5 (58 of 200 peaks).

### RNA-seq data processing and differential expression analysis

Kinnex data from the HPRC release 2 was downloaded for 206 available samples. For each donor, we merged full-length non-concatemer (FLNC) reads across sequencing libraries and aligned them to the corresponding diploid reference genome with pbmm2 (align –preset ISOSEQ –sort v.26.2.99). Genes were annotated using the CATv.1.3 annotations retrieved from (<u>the human pangenome data explorer</u>) except for in the HLA region where they were supplanted by ImmuAnnot; see “HLA annotations” below for more details. We used PacBio Iso-seq v26.2.0 collapse with the –do-not-collapse-extra-5exons option to identify transcript isoforms and quantify their supporting FLNC reads, followed by pigeon classify to classify the isoforms. Gene-level expression was calculated separately for each haplotype and normalized to counts per million (CPM).

To study allele-selective expression (ASE), we combined phased heterozygous variants from the HPRC-v2.0-mc-grch38.wave.vcf (https://s3-us-west-2.amazonaws.com/human-pangenomics/pangenomes/freeze/release2/minigraph-cactus/v2.0/hprc-v2.0-mc-grch38/hprc-v2.0-mc-grch38.wave.vcf.gz) with haplotype-specific expression estimates from pigeon. This file was missing HG00272, so only 205 samples were used for this analysis. By comparing the two haplotypes within heterozygous donors, we reduced the influence of batch effects because both alleles share the same cellular and technical conditions.

We used two approaches to assess ASE. First, we grouped variants occurring on the same haplotype into *cis* sets within driver and control regions and linked to protein-coding genes within 500kb. We compared expression between the reference and alternative allele haplotypes using two-sided paired *t*-tests, requiring at least 5 carriers to have expression data available, and applied multiple testing correction using the Benjamini-Hochberg method (FDR < 0.05). For each regulatory region, we selected the *cis* variant set with the most samples available for paired expression analysis. We compared the fraction of driver and control regions linked to significant ASE and measured the distance to the nearest gene showing significance. A control set of consensus peaks was obtained by first subsetting to peaks which showed no HSCA in any sample, and then sampling peaks to obtain similar distributions for the driver and control peak sets in terms of the total number of samples for which the consensus peak could be transferred, the fraction of samples with a heterozygous variant between the haplotypes at that peak, and the distribution of mean chromatin actuation across samples. We then used cumulative distribution plots to compare the fraction of driver and control regions with significant ASE genes at increasing distances up to 500 kb. Regions without significant ASE within 500 kb were included as having distances beyond this range.

For the second approach used to evaluate the effects of a specific driver variant (e.g. one that disrupted a transcription factor binding site), we tested heterozygous variants individually, without grouping into *cis* sets and without minimum carrier threshold. We measured allele-selective expression using the mean of the per-sample differences between the two haplotypes in a given variant across individuals, with significance measured by two-sided paired *t*-tests with B-H correction as above.

### Plasmid Fiber-seq library design and construction

From the 78-haplotype multiple sequence alignment of each peak from Phylo-FIRE, we selected the most common sequence carrying the driver variant (natural driver allele) and the most common sequence lacking them (natural non-driver allele). When these haplotypes also differed at other variants within the peak, we designed two synthetic alleles by removing the driver variant from the driver haplotype and introducing it into the non-driver haplotype. To fit a 6,000-oligo library, we excluded elements >294 nt, elements containing a NotI site or ≥14-nt homopolymer, and elements on unnamed contigs, then trimmed remaining peaks prioritizing alleles >68% GC and weakest predicted ΔFIRE. The final oligo pool (Twist Bioscience) comprised 6,000 oligos (152–350 nt) across 2,501 peaks (2,002 two-allele and 499 four-allele), flanked by 28-bp homology arms (5′-GCTTACTTAGATCGCAGATCTCGAGCCC-3′ and 5′-CGGCCAGTTAGGCCAGAGAAATGTTCTG-3′).

Oligos were PCR-amplified (10 cycles; Q5 Hot Start High-Fidelity Master Mix, NEB, M0494; primers 5′-GCTTACTTAGATCGCAGATCTCGAGC-3′ and 5′-CAGAACATTTCTCTGGCCTAACTGGC-3′), purified with 1.3× SPRI beads, and assembled into pGL4.11c_SV40 linearized with SmaI (NEB, R0141) and KpnI-HF (NEB, R3142) and column-purified (NEB, T1130) using NEBuilder HiFi (NEB, E5520; 5:1 insert-to-vector molar ratio, 50 °C for 1 h). Assemblies were electroporated into NEB 10-beta cells (NEB, C3020K), grown overnight under carbenicillin selection, Maxi-prepped (Zymo, D4203), and retransformed into methyltransferase-deficient electrocompetent ER2796 cells to remove endogenous bacterial methylation before final Maxi-prep isolation.

### Plasmid Fiber-seq and PacBio sequencing

HEK293T cells were cultured in DMEM (Thermo Fisher Scientific, 11995065) with 10% FBS (Fisher Scientific, FB12999102) and 1% penicillin–streptomycin (Fisher Scientific, 15070063) at 37 °C and 5% CO₂. Three 10-cm plates were each seeded with 2 × 10 cells, transfected the next day with 10 µg plasmid library using Lipofectamine LTX (Thermo Fisher Scientific, 15338100) in Opti-MEM (Fisher Scientific, 31985070), and harvested and pooled after 48 h. Plasmid Fiber-seq was performed as previously described^44^: 20×10^6^ pooled cells were divided into 10 aliquots of 2 × 10 cells, lysed on ice for 10 min in Buffer A (15 mM Tris-HCl pH 8.0, 15 mM NaCl, 60 mM KCl, 1 mM EDTA, 0.5 mM EGTA, 0.5 mM spermidine) with 0.025% final IGEPAL, and methylated in 60 µL Buffer A containing 0.8 mM SAM and 200 U in-house Hia5 at 25 °C for 10 min before stopping with 1% SDS. Plasmid DNA was extracted (Monarch Plasmid Miniprep Kit, NEB, T1110), pooled, digested with Plasmid-Safe ATP-Dependent DNase (Biosearch Technologies) at 37 °C across two overnight incubations (with fresh DNase and ATP supplementation) to deplete residual genomic DNA, linearized with NotI-HF (NEB, R3189), and prepared with the SMRTbell prep kit 3.0 (PacBio). Sequencing on one Revio SMRT Cell (SPRQ chemistry, 30 h movie) generated 12,272,973 HiFi reads.

### Read processing, accessibility, and allelic ΔFIRE

Reads were classified as plasmid-derived if ≥30% of sampled 31-mers (every 40 bp) matched the pGL4.11c_SV40 backbone (7,411,532 reads) and aligned with pbmm2 v26.1.0 (--preset HIFI --unmapped) to a 6,000-contig NotI-linearized allele reference. To resolve single-base allelic differences, each read’s insert ±50 bp window was globally aligned (Biopython PairwiseAligner: match +1, mismatch −1, gap open −2, gap extend −0.5) against all alleles of the aligned locus, loci with similar inserts, and secondary-alignment contigs, assigning reads to the unique highest-scoring allele (re-aligning reassigned reads and excluding ties or unstable reassignments; 6,409,941 assigned reads). m6A was called with jasmine v26.1.3 (ML ≥ 125), and nucleosomes and FIRE calls were generated with fibertools-rs v0.13.0 (ft add-nucleosomes, ft fire; default parameters). Downstream analyses retained uniquely assigned reads spanning the full insert with whole-read m6A rates of 0.02–0.3 per A/T base (3,139,265 reads), requiring ≥150 passing reads on both natural alleles (2,179 loci; median 529 reads per allele) or on all four alleles for four-allele analyses (414 loci).

A read was FIRE-positive if a FIRE call overlapped the insert by ≥1 bp; an allele’s FIRE rate was its FIRE-positive read fraction, and ΔFIRE was the difference in FIRE rate between alleles. Each natural allele was tested for accessibility against a matched-length plasmid backbone reference window (linearized coordinates 2,081–2,273) on reads spanning both windows using an exact one-sided McNemar test (Benjamini–Hochberg *q* < 0.05 across all 4,358 natural alleles; positive-control SV40 enhancer accessible on 100% of alleles; alternative origin-of-replication reference κ = 0.92). Peaks with ≥1 accessible natural allele were classified as informative (718) and the rest as non-informative (1,461). Natural-allele plasmid ΔFIRE (driver minus non-driver) was tested by two-sided Fisher’s exact test (Benjamini–Hochberg *q* < 0.05 across all 2,179 peaks; 100 allele-label permutations yielded a mean of 0.08 false positives).

### Comparison with endogenous genomic Fiber-seq

HPRC LCL genomic accessibility was obtained from the 39 library-selection Fiber-seq datasets as the clade-averaged fraction of FIRE-positive fibers overlapping each element; genomic ΔFIRE (driver minus non-driver clade) was compared with plasmid ΔFIRE using Spearman’s ρ (95% CI from 10,000 bootstrap resamples). Per-base genomic profiles at example loci (Fig. 4d,e) used the 20 GRCh38-aligned HPRC LCL Fiber-seq datasets sequenced with PacBio, retaining primary reads spanning the element ±100 bp with m6A rates in 0.02–0.3 and an exact sequence match to the natural driver or non-driver allele across the element ±15 bp; tracks display the per-base fraction of covering reads overlapping a FIRE call or a 20–60 bp FiberHMM footprint.

Endogenous accessibility in the same HEK293T stock (∼68× genomic Fiber-seq aligned to hg38; fibertools-rs v0.13.0) was evaluated by mapping library elements to hg38 and assigning primary fibers (MAPQ ≥ 20, spanning element ±5 bp) to the unique closest designed allele by global edit distance within max(3 bp, 2% of element length). Loci were deemed comparable when HEK293T carried both natural alleles (each ≥15% and ≥3 of ≥10 assigned fibers; 99.5% agreement with single-substitution variant calls) with ≥10 fibers per allele passing the 0.02–0.3 m6A filter (134 informative, 252 non-informative). Endogenous HEK293T ΔFIRE (driver minus non-driver) was tested by two-sided Fisher’s exact test (Benjamini–Hochberg–corrected across all 435 testable loci) and compared with plasmid ΔFIRE by Spearman’s ρ (10,000 bootstraps). Concordance was defined as matching ΔFIRE sign at informative peaks, or absence of an effect (*q* < 0.05 and |ΔFIRE| ≥ 0.05) in both assays at non-informative peaks.

### Transcription factor motif and footprint analysis

Each insert plus 30 bp of flanking plasmid sequence on both sides was scanned on both strands with FIMO v5.5.9 (--text --thresh 1e-3; zero-order Markov background built from all 6,000 inserts with fasta-get-markov -m 0) against HOCOMOCO v14 (H14CORE) and JASPAR 2026 CORE vertebrates non-redundant. Motif changes were scored on the driver-isolated allele pair (natural pair for two-allele peaks; driver haplotype ± driver variant for four-allele peaks) using each allele’s minimum p-value among hits overlapping the variant (floor 10⁻³). Using HOCOMOCO v14 (cross-checked with JASPAR 2026), a motif was called altered when the stronger-matching allele had p ≤ 10⁻, the p-value ratio was ≥10-fold, and the variant position had information content ≥1 bit, classified as gain or loss by whether the driver variant improved the match (grouping CTCF and CTCFL as CTCF). Sequence logos in Fig. 4d,e are JASPAR MA0139.2 (CTCF) and MA0076.3 (ELK4).

Footprints were called with FiberHMM v2.12.0 (fiberhmm-call --enzyme hia5 --seq pacbio --min-mapq 0; bundled model, linear mode) on filtered plasmid reads and the 20 HPRC LCL datasets, defining 20–60 bp footprints as TF-sized. Each peak was scored at one representative motif site (its strongest altered CTCF/CTCFL motif if present, otherwise its largest fold-change motif) mapping coordinates from the better-matching allele to the alternate allele via alignment. Occupancy (fraction of spanning reads with a TF footprint overlapping the site by ≥1 bp) was compared between alleles by two-sided Fisher’s exact test (Benjamini–Hochberg *q* < 0.05 across FIRE-significant peaks). Within CTCF/CTCFL and non-CTCF groups, directional agreement with motif gain/loss was tested against 50% by two-sided exact binomial tests for both plasmid ΔFIRE (all peaks) and footprint occupancy (significantly changed peaks). For co-binding, single-molecule occupancy calls were assembled into a 2 × 2 contingency table (CTCF bound/unbound versus NFI bound/unbound), treating individual molecules as independent observations. Co-binding odds ratios (ORs), exact 95% confidence intervals, and two-sided P values testing the null hypothesis of independence (OR = 1) were computed using Fisher’s exact test in SciPy v1.12.0.

### Regional enrichment of driver variants

Within each chromosome, we ordered the peaks that were testable for HSCA by CHM13 position. We then grouped them into windows of 200 consecutive peaks, with a new window every 50 peaks (385 windows). For each window, we used a one-sided binomial test to compare the number of peaks with at least one driver variant against the genome-wide rate (3,224 of 23,018 tested peaks, 14.0%), and corrected for multiple testing using Benjamini–Hochberg.

### HLA annotation

HLA allele calling was performed using *Immuannot*^45^ on the finalized HPRC assemblies using the IMGT database update from February 2024. To produce a set of accurate annotations for genes in the HLA region, which contain highly homologous sequences that can lead to mis-mapping, we replaced the CATv.1.3 annotations for any genes called by *Immuannot* in the MHC region. We also removed several CAT annotations that were erroneously present in all samples, including *MICB*, *HLA-DB5* and pseudogenes *HLA-DRB6, HLA-DRB9* and *HLA-DPA3.* For HLA genes included in expression analysis, we also manually evaluated the effects of these annotation changes and validated counts against Kinnex read alignments in IGV. The MHC region was defined as in literature as *GABBR1* through *KIFC1*, and any driver peaks that fell within this region were annotated by comparison to existing annotations in CHM13 and GRCh38 in the UCSC Genome Browser. Alignments between HLA genes was performed using donor-specific coordinates defined by *Immuannot*, aligned all vs. all with *minimap2,* and visualized using *SVbyEye*.

### Identifying the LTR13 insertion

We identified the presence of LTR13 (and LTR5) in our *SVbyEye* alignments, and extracted the insertion sequence from the HPRC2 donors followed by alignment with MAFFT to define a 1,004 bp consensus sequence, which we refer to as the custom contig. This sequence was confirmed to be LTR13 (or LTR5) by comparing to published sequence. Haplotyping of the HPRC donors was performed by *minimap2,* and confirmed by aligning the LTR13 consensus sequence to each of the donor’s two assembled haplotypes with BLAST (insertion present on a haplotype when a hit matches 99% or higher identity). To develop a method to haplotype donors without a reference assembly (i.e. biobank samples), we obtained FASTQ files from a set of 33 HPRC donors, realigned reads with *bwa-mem2* to the custom reference, and counted reads mapped to the custom contig with samtools. We normalized the custom-contig read count to each donor’s autosomal depth, defined as the median of per-chromosome median read counts over 440 random 1,004 bp regions (20 per autosome, across 22 chromosomes). We classified donors with a three-component Gaussian mixture model (mclust, G = 3) on the normalized depth read counts, with components ordered by mean and labeled as ‘0’, ‘1’, and ‘2’. These classifications (0=absent, 1=heterozygous, and 2=homozygous for LTR13) matched classifications produced by *minimap2* and BLAST methods. For the All of Us Biobank, short-read WGS CRAMs (v8) available on the All of Us workbench had been aligned to the GRCh38 assembly which includes alternate haplotype contigs for the MHC. Using a test set of n=126 donors (**Supplementary Figure 6c**), we first tried the method above to realign CRAM files to our custom reference containing LTR13; however, at the biobank scale, this was too computationally intensive and not financially practical. The custom-contig approach in All of Us workbench took 16-19 hours per sample on a standard workbench virtual machine, at a cost of ∼$16 per sample for ∼400,000 total samples. Instead, we identified full-length LTR13 using BLAST in two non-primary (ALT) contigs of GRCh38, chr6_GL000256v2_alt (positions 4,065,142 to 4,066,145, 99.6% identity, 4 mismatches over 1,004 bp) and chr6_GL000252v2_alt (positions 3,908,740 to 3,909,742, 99.4% identity, 5 mismatches). Since reads from the insertion already align to these two ALT regions in the existing All of Us CRAMs, the insertion dosage could be determined without realignment. For each sample, we counted reads in the two ALT regions with samtools. Normalized depth was calculated as above. Among heterozygotes, reads from the insertion were divided between the two near-identical ALT regions in proportions that vary by sample, so neither region alone tracks the custom contig sequence depth. We observed that the sum of the two normalized depths tracked the custom-contig read depth across samples, so we used the sum of the normalized depth of the two ALT contigs to obtain one value per sample for classifying LTR13 dosage. We classified samples using the sum of the two chr6 ALT contigs normalized depth with a two-stages Gaussian mixture model. Samples with normalized depth below 0.1 were categorized as absent. The remaining samples were fit with a two-component Gaussian mixture model (mclust, G = 2) and assigned to one or two haplotypes by component mean. Classification from the ALT-region depth and from the custom-contig depth was 100% concordant for every sample, so the two approaches were 100% concordant (**Supplementary Figure 6c**). The ALT contig approach was therefore sufficient to call the insertion dosage at a fraction of the computational and financial cost (e.g., < 1 minute and < $1 per sample). The total sample size used for LTR13 allele frequency analysis in the AllOfUs Biobank was 20,247 participants, which pools HLA-linked autoimmune disease case cohorts (Celiac, multiple sclerosis, rheumatoid arthritis, systemic lupus erythematosus, and type 1 diabetes) and their shared controls (n=8,302).

## Data availability

Sequencing data and diploid genome assemblies for the HPRC Release 2 samples are publicly available through the HPRC Data Explorer (https://data.humanpangenome.org/), the HPRC AWS and Google Cloud buckets, AnVIL, and SRA BioProject PRJNA730823. Additionally, processed Fiber-seq CRAM files aligned to each donor-specific assembly are available in the HPRC AWS bucket (s3://human-pangenomics/working/) under each sample’s raw_data/*/fiberseq/ directory. The Fiber-seq pangenome, consensus FIRE peaks, and per-sample peak calls are publicly available, with file descriptions and download instructions at https://fiberseq.github.io/data-access.html#hprc-r2-fiber-seq-data. bonFIRE output tables (matrix file, sequence file, consensus peak summary) in formats consistent with downstream analysis script in ttps://github.com/fiberseq/bonFIRE are availabe at https://doi.org/10.5281/zenodo.24699021. The plasmid Fiber-seq data for the HPRC driver-variant plasmid library and LTR13 construct are available from SRA BioProject PRJNA1567339. Allele-selective expression data (individual variant) and a summary of HLA allele calls are publicly available at https://doi.org/10.5281/zenodo.24699021.

## Software availability

The pangenome graph and consensus peak outputs were generated with *bonFIRE* (https://github.com/fiberseq/bonFIRE). The results reported here can be reproduced with the version tagged hprc-apr2026-repro (commit 2302097). phylo-FIRE, used to attribute haplotype-selective chromatin accessibility to driver variants, is available at https://github.com/vollgerlab/phylo-FIRE. Code to reproduce the panels on driver-variant results and the MHC driver-variant enrichment is available at https://github.com/mrvollger/HPRC-2-Fiber-seq-figures. Code to reproduce panels of global consensus peak analyses (Figures 1,2; Supplementary Figures 1,3; Supplementary Figure 6a,b) can be found at https://github.com/minkinaa/bonFIRE_HPRC2_figures/. Code to reproduce plasmid Fiber-seq analysis, SVbyEye visualizations, and allele-selective expression analysis is available at https://github.com/minkinaa/bonFIRE_HPRC2_figures. Data and code for the AllOfUs BioBank analysis can be found here: https://github.com/Sakaue-Lab/HLA-seq-var. Supporting files are available here: https://doi.org/10.5281/zenodo.24699021.

## Declaration of Generative AI and AI-assisted Technologies in the Writing Process

During the preparation of this work, the authors used LLMs in order to assist with specific programming tasks, and on rare occasions to improve the language of the manuscript. After using these services, the authors reviewed and edited the content as needed and take full responsibility for the content of the published article.

## Human Pangenome Reference Consortium Version 2 Authors

Derek Albracht^1^, Ivan A. Alexandrov^2^, Jamie Allen^3^, Alawi A. Alsheikh-Ali^4^, Nicolas Altemose^5^, Casey Andrews^6^, Dmitry Antipov^7^, Lucinda Antonacci-Fulton^1^, Mobin Asri^8^, Marcelo Ayllon^9^, Jennifer R. Balacco^10^, Floris P. Barthel^11^, Edward A. Belter Jr^1^, Halle D. Bender^8^, Andrew P. Blair^8^, Davide Bolognini^12^, Katherine E. Bonini^13^, Christina Boucher^14^, Guillaume Bourque^15,16,17^, Silvia Buonaiuto^18^, Shuo Cao^18^, Andrew Carroll^19^, Ann M. Mc Cartney^8^, Monika Cechova^8^, Mark J.P. Chaisson^20^, Pi-Chuan Chang^19^, Xian Chang^8^, Jitender Cheema^3^, Haoyu Cheng^21^, Claudio Ciofi^22^, Hiram Clawson^8^, Sarah Cody^1^, Vincenza Colonna^18^, Holland C. Conwell^23^, Robert Cook-Deegan^24^, Mark Diekhans^8^, Maria Angela Diroma^22^, Daniel Doerr^25,26,27^, Zheng Dong^6^, Danilo Dubocanin^5^, Richard Durbin^28,29^, Jana Ebler^25,30^, Evan E. Eichler^9,31^, Jordan M. Eizenga^8^, Parsa Eskandar^8^, Eddie Ferro^14^, Anna-Sophie Fiston-Lavier^32,33^, Sarah M. Ford^23^, Willard W. Ford^34^, Giulio Formenti^10^, Adam Frankish^3^, Mallory A. Freeberg^3^, Qichen Fu^6^, Stephanie M. Fullerton^35^, Robert S. Fulton^1^, Yan Gao^36^, Gage H. Garcia^9^, Obed A. Garcia^37^, Joshua M.V. Gardner^8^, Shilpa Garg^38^, Erik Garrison^18^, Nanibaa’ A. Garrison^39,40,41^, John E. Garza^1^, Margarita Geleta^42^, Mohammadmersad Ghorbani^43^, Tina A. Graves-Lindsay^1^, Richard E. Green^23^, Cristian Groza^44^, Bida Gu^20^, Andrea Guarracino^11,18^, Melissa Gymrek^45^, Maximilian Haeussler^8^, Leanne Haggerty^3^, Ira M. Hall^46,47^, Nancy F. Hansen^7^, Yue Hao^11^, Mohammad Amiruddin Hashmi^4^, David Haussler^8^, Prajna Hebbar^8^, Peter Heringer^25,26,27^, Glenn Hickey^8^, Todd L. Hillaker^8^, S. Nakib Hossain^3^, Neng Huang^36,48^, Sarah E. Hunt^3^, Toby Hunt^3^, Alexander G. Ioannidis^5,8^, Nafiseh Jafarzadeh^8^, Nivesh Jain^10^, Erich D. Jarvis^10,31^, Maryam Jehangir^11^, Juan Jiang^6^, Eimear E. Kenny^13^, Juhyun Kim^7^, Bonhwang Koo^10^, Sergey Koren^7^, Milinn Kremitzki^1,6^, Charles H. Langley^49^, Ben Langmead^50^, Heather A. Lawson^6^, Daofeng Li^6^, Heng Li^36,48^, Wen-Wei Liao^46,47^, Jiadong Lin^9^, Tianjie Liu^6^, Glennis A. Logsdon^51^, Ryan Lorig-Roach^8^, Jonathan LoTempio Jr^52^, Hailey Loucks^8^, Jane E. Loveland^3^, Jianguo Lu^53^, Shuangjia Lu^46,47^, Julian K. Lucas^8^, Walfred Ma^20^, Juan F. Macias-Velasco^1,6,54^, Kateryna D. Makova^55^, Maximillian G. Marin^36,48^, Christopher Markovic^1^, Tobias Marschall^25,30^, Franco L. Marsico^18^, Fergal J. Martin^3^, Mira Mastoras^8^, Capucine Mayoud^32^, Brandy McNulty^8^, Jack A. Medico^10^, Julian M. Menendez^8^, Karen H. Miga^8^, Anna Minkina^56^, Matthew W. Mitchell^57^, Saswat K. Mohanty^58^, Younes Mokrab^43,59,60^, Jean Monlong^61^, Shabir Moosa^43^, Avelina Moreno-Ochando^62,63^, Shinichi Morishita^64^, Jonathan M. Mudge^3^, Katherine M. Munson^9^, Njagi Mwaniki^65^, Nasna Nassir^4^, Chiara Natali^22^, Shloka Negi^8^, Lingbin Ni^9^, Adam M. Novak^8^, Faith Okamoto^8^, Pilar N. Ossorio^66^, Chie Owa^64^, Sadye Paez^10^, Benedict Paten^8^, Clelia Peano^12,67^, Adam M. Phillippy^7^, Brandon D. Pickett^7^, Laura Pignata^18^, Nadia Pisanti^65^, David Porubsky^9,68^, Pjotr Prins^18^, Anandi Radhakrishnan^8^, T. Rhyker Ranallo-Benavidez^11^, Brian J. Raney^8^, Mikko Rautiainen^69^, Alessandro Raveane^12^, Luyao Ren^9,31^, Arang Rhie^7^, Fedor Ryabov^70,71^, Samuel Sacco^23^, Farnaz Salehi^18^, Michael C. Schatz^50,72^, Laura B. Scheinfeldt^73^, Aarushi Sehgal^34^, William E. Seligmann^23^, Mahsa Shabani^74^, Kishwar Shafin^19^, Shadi Shahatit^32^, Ruhollah Shemirani^13^, Vikram S. Shivakumar^50^, Swati Sinha^3^, Jouni Sirén^8^, Linnéa Smeds^58^, Steven J. Solar^7^, Marco Sollitto^10,22^, Nicole Soranzo^12,28,75^, Andrew B. Stergachis^9,56^, Marie-Marthe Suner^3^, Yoshihiko Suzuki^64^, Arda Söylev^25,30^, Ahmad Abou Tayoun^76,77^, Jack A.S. Tierney^3^, Chad Tomlinson^1^, Francesca Floriana Tricomi^3^, Mohammed Uddin^4,78^, Matteo Tommaso Ungaro^23,79^, Rahul Varki^14^, Flavia Villani^18^, Ivo Violich^8^, Mitchell R. Vollger,^56^, Brian P. Walenz^7^, Charles Wang^80^, Lisa E. Wang^13^, Ting Wang^1,6,54^, Aaron M. Wenger^81^, Conor V. Whelan^10^, Zilan Xin^6^, Zheng Xu^6^, Kai Ye^82^, DongAhn Yoo^9^, Wenjin Zhang^6^, Ying Zhou^36^, Xiaoyu Zhuo^6^, Giulia Zunino^12^

## Human Pangenome Reference Consortium Version 2 Author Affiliations

^1^ McDonnell Genome Institute, Washington University School of Medicine, St. Louis, MO 63108, USA

^2^ Department of Human Molecular Genetics and Biochemistry, Faculty of Medical and Health Sciences, Tel Aviv University, Tel Aviv 69978, Israel

^3^ European Molecular Biology Laboratory, European Bioinformatics Institute (EMBL-EBI), Wellcome Genome Campus, Hinxton, Cambridge CB10 1SD, UK

^4^ Center for Applied and Translational Genomics (CATG), Mohammed Bin Rashid University of Medicine and Health Sciences, Dubai Health, Dubai, UAE

^5^ Department of Genetics, Stanford University, Palo Alto, CA 94304 USA

^6^ Department of Genetics, Washington University School of Medicine, St. Louis, MO 63110, USA

^7^ Genome Informatics Section, Center for Genomics and Data Science Research, National Human Genome Research Institute, National Institutes of Health, Bethesda, MD 20892, USA

^8^ UC Santa Cruz Genomics Institute, University of California, Santa Cruz, CA 95060, USA

^9^ Department of Genome Sciences, University of Washington School of Medicine, Seattle, WA 98195, USA

^10^ The Vertebrate Genome Laboratory, The Rockefeller University, New York, NY 10065, USA

^11^ Bioinnovation and Genome Sciences, The Translational Genomics Research Institute (TGen), Phoenix, AZ 85004, USA

^12^ Human Technopole, Milan, Italy

^13^ Institute for Genomic Health, Icahn School of Medicine at Mount Sinai, New York, NY 10029, USA

^14^ Department of Computer and Information Science and Engineering, University of Florida, Gainesville, FL 32611, USA

^15^ Canadian Center for Computational Genomics, McGill University, Montréal, QC H3A 0G1, Canada

^16^ Department of Human Genetics, McGill University, Montréal, QC H3A 0G1, Canada

^17^ Victor Phillip Dahdaleh Institute of Genomic Medicine, Montréal, QC H3A 0G1, Canada

^18^ Department of Genetics, Genomics and Informatics, University of Tennessee Health Science Center, Memphis, TN 38163, USA

^19^ Google LLC, Mountain View, CA 94043, USA

^20^ Quantitative and Computational Biology, University of Southern California, Los Angeles, CA 90089, USA

^21^ Department of Biomedical Informatics and Data Science, Yale School of Medicine, New Haven, CT 06510, USA

^22^ Department of Biology, University of Florence, Sesto Fiorentino, FI 50019, Italy

^23^ Department of Ecology and Evolutionary Biology, University of California, Santa Cruz, CA 95060, USA

^24^ Arizona State University, Consortium for Science, Policy & Outcomes, Washington, DC 20006, USA

^25^ Center for Digital Medicine, Heinrich Heine University Düsseldorf, Düsseldorf, NRW, DE

^26^ Department for Endocrinology and Diabetology at the Medical Faculty and University Hospital Düsseldorf, Heinrich Heine University Düsseldorf, Düsseldorf, NRW, DE

^27^ Paul-Langerhans-Group Computational Diabetology, German Diabetes Center (DDZ) and Leibniz Institute for Diabetes Research, Düsseldorf, NRW, DE

^28^ Wellcome Sanger Institute, Genome Campus, Hinxton, CB10 1RQ, UK

^29^ Department of Genetics, University of Cambridge, Cambridge, CB2 3EH, UK

^30^ Institute for Medical Biometry and Bioinformatics, Medical Faculty and University Hospital Du sseldorf, Heinrich Heine University, Du sseldorf, NRW, DE

^31^ Howard Hughes Medical Institute, Chevy Chase, MD 20815, USA

^32^ ISEM, Univ Montpellier, CNRS, IRD, Montpellier, FR

^33^ Institut Universitaire de France, Paris, FR

^34^ Department of Computer Science and Engineering, University of California San Diego, La Jolla, CA 92093, USA

^35^ Department of Bioethics & Humanities, University of Washington School of Medicine, Seattle, WA 98195, USA

^36^ Department of Data Science, Dana-Farber Cancer Institute, Boston, MA 02215, USA

^37^ Department of Anthropology, University of Kansas, Lawrence, KS 66045, USA

^38^ School of Health Sciences, University of Manchester, Manchester M13 9PL, UK

^39^ Traditional, ancestral and unceded territory of the Gabrielino/Tongva peoples, Institute for Society & Genetics, University of California, Los Angeles, Los Angeles, CA 90095, USA

^40^ Traditional, ancestral and unceded territory of the Gabrielino/Tongva peoples, Institute for Precision Health, David Geffen School of Medicine, University of California, Los Angeles, Los Angeles, CA 90095, USA

^41^ Traditional, ancestral and unceded territory of the Gabrielino/Tongva peoples, Division of General Internal Medicine & Health Services Research, David Geffen School of Medicine, University of California, Los Angeles, Los Angeles, CA 90095, USA

^42^ Department of Electrical Engineering and Computer Science, University of California, Berkeley, Berkeley, CA 94720, USA

^43^ Medical and Population Genomics Lab, Sidra Medicine, Doha, Qatar

^44^ Montreal Heart Institute, Montréal, QC, Canada

^45^ Department of Pediatrics, University of California San Diego, La Jolla, CA 92093, USA

^46^ Center for Genomic Health, Yale University School of Medicine, New Haven, CT 06510, USA

^47^ Department of Genetics, Yale University School of Medicine, New Haven, CT 06510, USA

^48^ Department of Biomedical Informatics, Harvard Medical School, Boston, MA 02115, USA

^49^ Department of Evolution and Ecology and the Center for Population Biology, University of California, One Shields, Davis, CA 95616, USA

^50^ Department of Computer Science, Johns Hopkins University, Baltimore, MD 21218, USA

^51^ Department of Genetics, Epigenetics Institute, Perelman School of Medicine, University of Pennsylvania, Philadelphia, PA 19104, USA

^52^ Department of Pediatrics, Division of Genetics, School of Medicine, University of California, Irvine, CA 92697, USA

^53^ Sun Yat-sen University, Guangzhou, China

^54^ Edison Family Center for Genome Sciences & Systems Biology, Washington University School of Medicine, St. Louis, MO 63110, USA

^55^ Department of Biology and Center for Medical Genomics, Penn State University, University Park, PA 16802, USA

^56^ Division of Medical Genetics, Department of Medicine, University of Washington School of Medicine, Seattle, WA 98195, USA

^57^ The Jackson Laboratory for Genomic Medicine, Farmington, CT 06032, USA

^58^ Department of Biology, Penn State University, University Park, PA 16802, USA

^59^ Department of Biomedical Science, College of Health Sciences, Qatar University, Doha, Qatar

^60^ Department of Genetic Medicine, Weill Cornell Medicine-Qatar, Doha, Qatar

^61^ IRSD - Digestive Health Research Institute, University of Toulouse, INSERM, INRAE, ENVT, UPS, Toulouse, FR

^62^ MATCH biosystems, S.L., Elche, Spain

^63^ Universidad Miguel Hernández de Elche, Elche, Spain

^64^ Department of Computational Biology and Medical Sciences, The University of Tokyo, Kashiwa, Chiba 277-8561, Japan

^65^ Department of Computer Science, University of Pisa, Pisa, Italy

^66^ Law School, University of Wisconsin-Madison, Madison, WI 53706, USA

^67^ Institute of Genetics and Biomedical Research, UoS of Milan, National Research Council, Milan, Italy

^68^ Genome Biology Unit, European Molecular Biology Laboratory (EMBL), Heidelberg, DE

^69^ Institute for Molecular Medicine Finland, Helsinki Institute of Life Science, University of Helsinki, Helsinki, Finland

^70^ The Center for Bio- and Medical Technologies, Moscow, RUS

^71^ Centre for Biomedical Research and Technology, HSE University, Moscow, RUS

^72^ Department of Biology, Johns Hopkins University, Baltimore, MD 21218, USA

^73^ Coriell Institute for Medical Research, Camden, NJ 08103, USA

^74^ University of Amsterdam, Amsterdam, Netherlands

^75^ School of Clinical Medicine, University of Cambridge, Cambridge, CB2 0SP, UK

^76^ Center for Genomic Discovery, Mohammed Bin Rashid University, Dubai Health, UAE

^77^ Dubai Health Genomic Medicine Center, Dubai Health, UAE

^78^ GenomeArc Inc, Mississauga, ON, Canada

^79^ Department of Biology and Biotechnologies “Charles Darwin”, University of Rome “La Sapienza”, Rome 00185, IT

^80^ Center for Genomics, Loma Linda University School of Medicine, Loma Linda, CA 92350, USA

^81^ PacBio, Menlo Park, CA 94025, USA

^82^ The first affiliated hospital of Xi’an Jiaotong University, Xi’an Jiaotong University, Xi’an, Shaanxi, 710049, China

