## Supplementary Figures for "Genetic drivers of chromatin variation across the human pangenome"

### Supplementary Figure 1

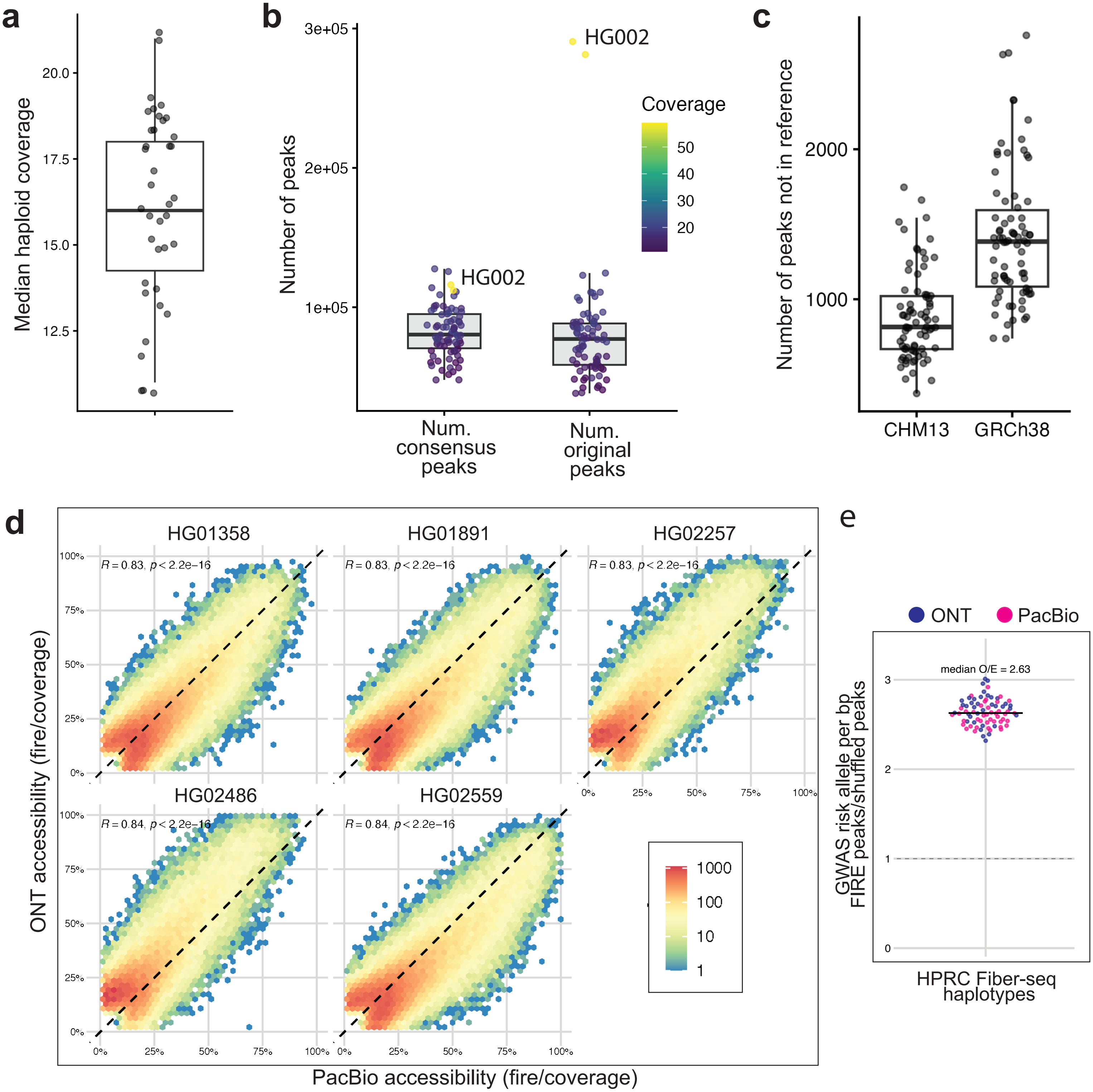

### Supplementary Figure 2

#### **a** FIRE peak transfer between assemblies

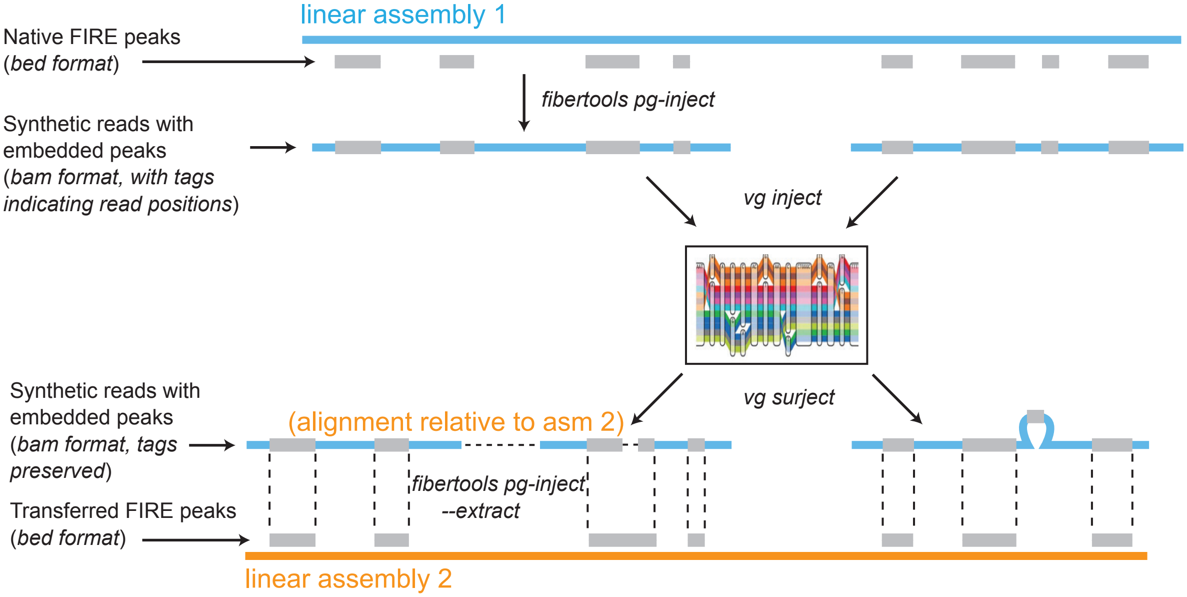



#### **b** bonFIRE output metadata summary

##### Main FIRE actuation matrix with metadata

| | | (Each category associated with multuple metadata columns) | | | | | (can be added during downstream processing) | |
| --- | --- | --- | --- | --- | --- | --- | --- | --- |
| sample | peak_id | FIRE actuation data (raw counts) | Native cons.peak coordinates | Reference peak? (CHM13) | Seconary ref. peak? (GRCh38) | Originally-called peak position | Is peak? | haplotype selective? |
| asm1-h1 | | | [ ] | T | T | [ ] | T | F |
| asm1-h1 | | | [ ] | T | F | [ ] | T | T |
| asm1-h1 | | | [ ] | F | F | [ ] | T | NA |
| asm1-h2 | | | [ ] | T | T | [ ] | T | F |
| asm1-h2 | | | [ ] | T | F | NA | F | T |
| asm1-h2 | | | NA | F | F | NA | NA | NA |

##### Seq. file

| native peak sequence |
| --- |
| AATGC ... |
| CCATG ... |
| NA |
| AATGC ... |
| CAATG ... |
| NA |

##### FIRE actuation matrix plot

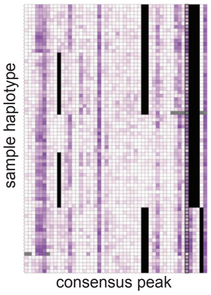



##### Consensus peak summary

| | | (may be associated with multiple summary columns) | | | | (can be added during downstream processing) | |
| --- | --- | --- | --- | --- | --- | --- | --- |
| peak_id | consensus assembly | Reference (CHM13) chrom | In CHM13? (+ coords, if T) | In GRCh38? (+ coords, if T) | Order on CHM13 | Num. haplotypes to which peak transfers | Num. samples with peak |
| | CHM13 | chr6 | T | T | 1 | 78 | 54 |
| | CHM13 | chr6 | T | F | 2 | 78 | 25 |
| | **asm1-h1** | chr6 | F | F | 3 | 6 | 5 |
| | **asm1-h1** | chr6 | F | F | 4 | 6 | 1 |
| | CHM13 | chr6 | T | T | 5 | 67 | 67 |
| | **asm1-h2** | chr6 | F | F | 6 | 2 | 2 |
| | CHM13 | chr6 | T | T | 7 | 24 | 4 |

### Supplementary Figure 3

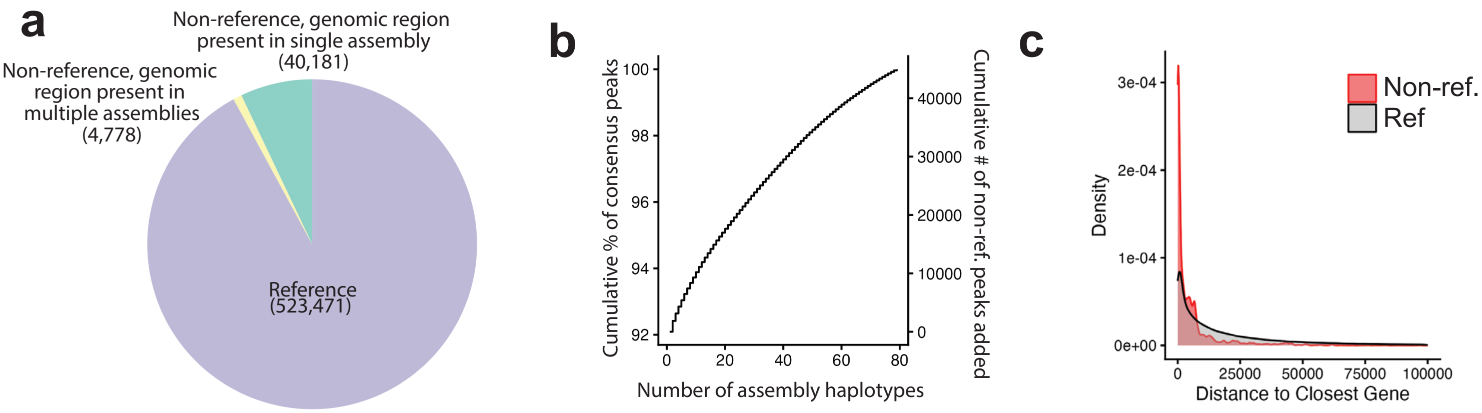

### Supplementary Figure 4

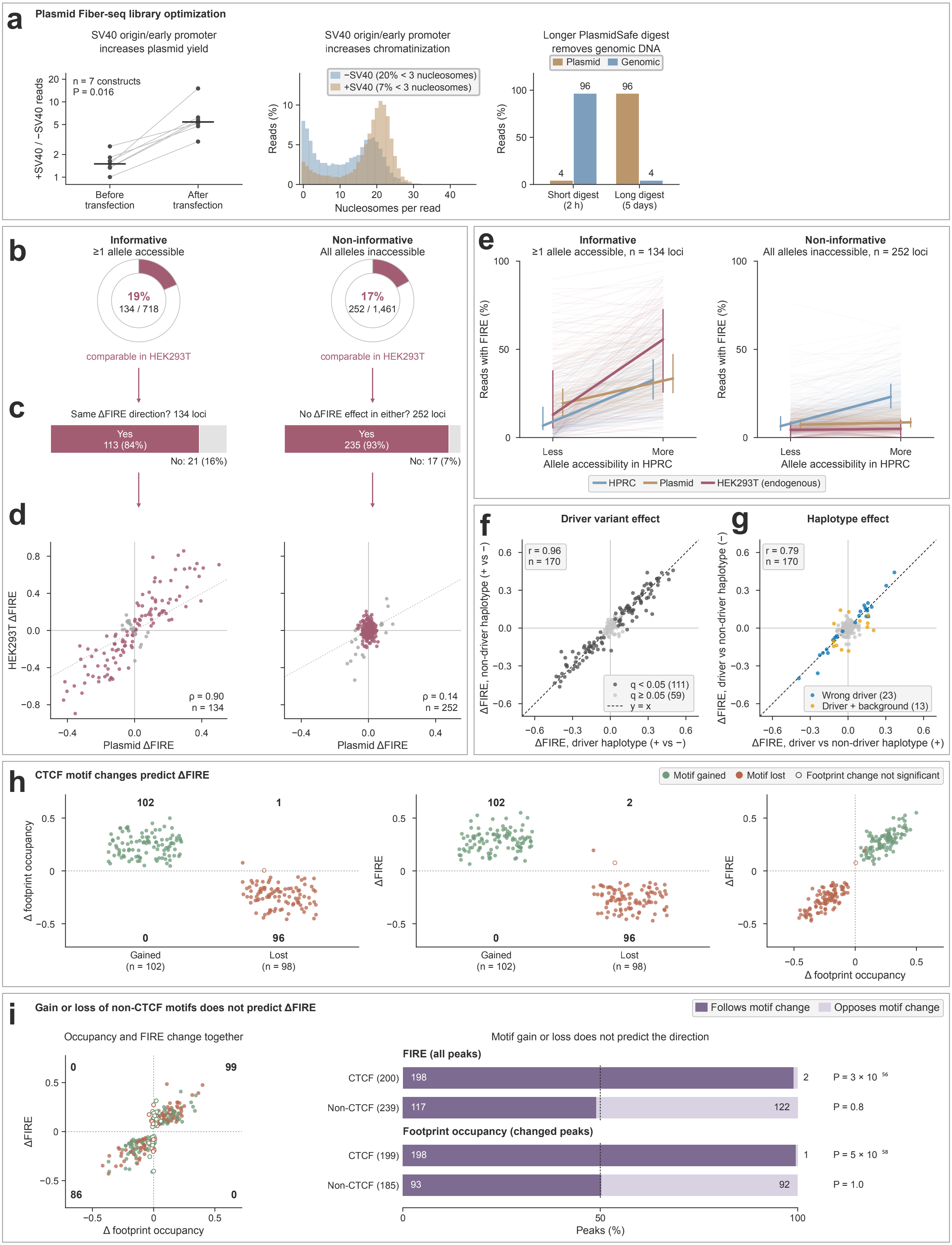

### Supplementary Figure 5

**a** **Allele-selective expression - including non-significant genes**

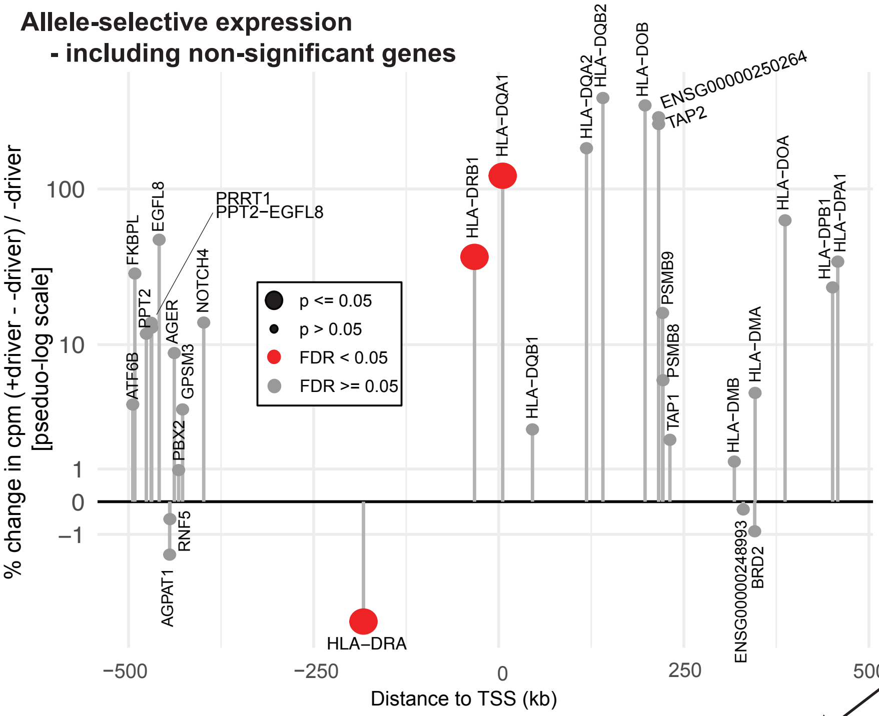



**b** **Single molecule footprinting data at the XL9 CTCF and NFI motifs**

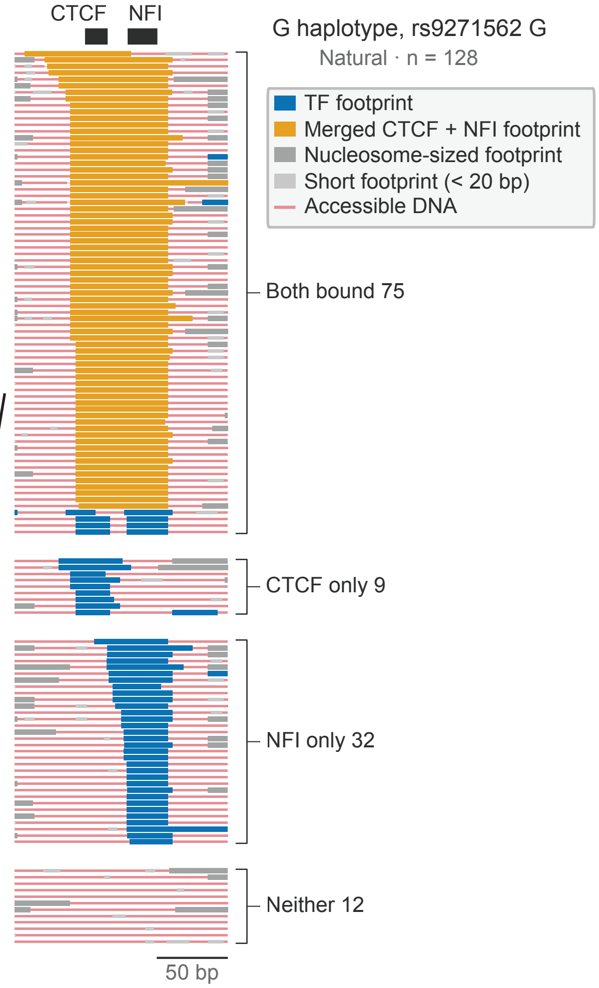



**c** **Co-binding of CTCF and NFI**

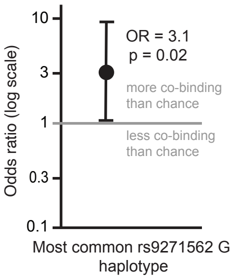

### Supplementary Figure 6

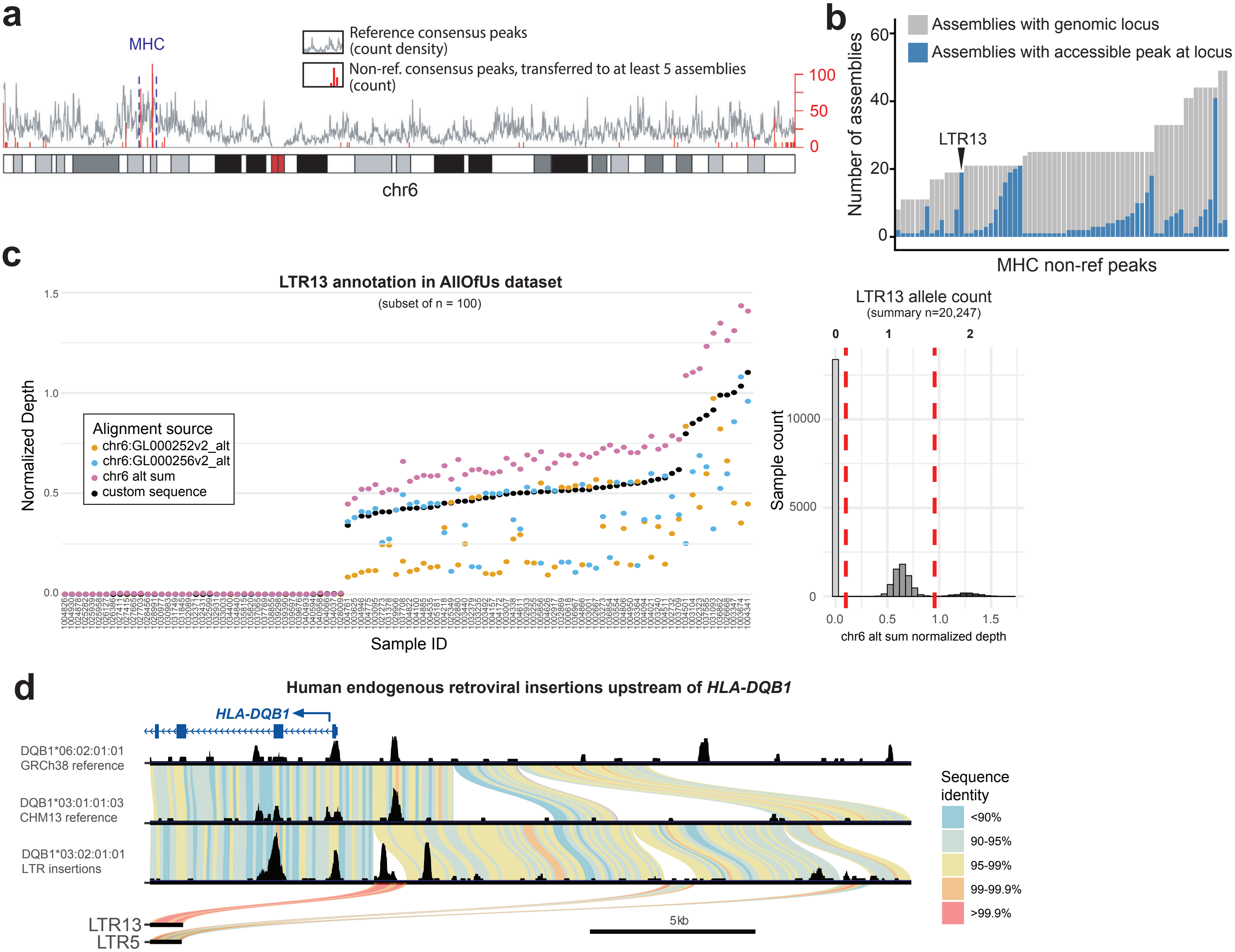
